# A call to acquire MS/MS data on adducts in untargeted metabolomics: Differentiating sugar phosphates as a case study

**DOI:** 10.64898/2026.12.07.771973

**Authors:** Triston Groff, Yunwon Kang, Michaela Schwaiger-Haber, Ronald Fowle-Grider, Kevin Cho, Allison B. Grenell, Hao Zhang, Gary J. Patti

## Abstract

A given metabolite can appear in liquid chromatography/mass spectrometry (LC/MS) data as multiple different precursor ion types. In untargeted metabolomics, these signals are often regarded as a nuisance and excluded from downstream MS/MS experiments. Here, we demonstrate that MS/MS data from different precursor ion types can provide unique information that enhances compound identification. First, using the NIST23 tandem spectral library, we performed a substructure-precursor enrichment analysis to identify which precursor ion types are formed by specific metabolite substructures. From more than 9,000 structure-ion associations, we focused on sugar phosphates as a proof of concept because they represent a large collection of biochemically significant metabolites. Further, many sugar phosphates are structural isomers that cannot be differentiated on the basis of MS/MS data from protonated or deprotonated precursors alone. Using MS/MS spectra from both the NIST23 tandem spectral library and in-house standards, we show that fragmentation pathways are specific to precursor ion type, with fragments from sodium adducts providing the strongest isomer specificity. To showcase broad utility, we developed and validated a semi-quantitative multiple reaction monitoring (MRM) method that incorporates isomer-specific fragment ions identified from high-resolution [M+Na]^+^ and [M-H]^-^ spectra. Our approach enabled separation of all hexose 1-phosphate and hexose 6-phosphate positional isomers as well as ribose 5-phosphate, ribose 1-phosphate, ribulose 5-phosphate, and xylulose 5-phosphate. Molecular differentiation was achieved without ion pairing or derivatization. Application to mouse tissue highlighted the complementary nature of the different precursor ions for specificity, precision, and sensitivity. Sodium adducts lowered the limit of detection for galactose 1-phosphate, reduced coefficient-of-variation values during quantitation of species with partial chromatographic separation, and a sodium-adduct transition uniquely distinguished inositol 1-phosphate from coeluting glucose 1-phosphate in brain.

## INTRODUCTION

In a standard untargeted metabolomics experiment performed with liquid chromatography/mass spectrometry (LC/MS), it is routine to measure thousands of signals from complex biological samples^1^. The majority of these signals do not represent unique metabolites of biological relevance and instead arise from contaminants, artifacts, and redundancies^2^. Contaminants and artifacts do not correspond to molecules originating from the sample itself. They are introduced by external sources during sample handling and analysis, such as impurities in the mobile phase^3,4^. Redundancies, also known as peak degeneracies, occur when a single metabolite gives rise to multiple distinct signals. A number of factors contribute to redundancy, including formation of different precursor ion types such as [M+H]^+^ and [M+Na]^+^.^5^ The extent of redundancies can be substantial, with some metabolites producing more than 100 distinct signals^6^.

Contaminants, artifacts, and redundancies are often referred to as “noise” or “junk” in untargeted metabolomics^7–9^. They are primarily regarded as a nuisance that increase data complexity, thereby making compound identification more challenging. As such, it has become standard practice to filter signals corresponding to contaminants, artifacts, and redundancies from untargeted metabolomics datasets to facilitate interpretation^6,10–15^. The underlying principle is to reduce the data burden without losing metabolome coverage. The approach has been reinforced by historical limitations in MS/MS acquisition speeds^16^. Conveniently, once data reduction is performed, the number of unique and biologically relevant signals remaining has been in the general range of what can be targeted for MS/MS in a single analytical run^17^.

A recent development in the field of mass spectrometry has been the introduction of instruments with faster MS/MS acquisition speeds, namely the Orbitrap Astral^18^ and the ZenoTOF 8600^19,20^. These systems provide extra capacity to collect MS/MS spectra for additional signals beyond those that are unique and biological. A fundamental question is whether untargeted metabolomics will benefit from this extra fragmentation data. In this work, we aimed to evaluate the utility of collecting MS/MS data on redundant signals. Specifically, we focus on a subclass of redundancies that can be represented as [M+X]^+^or [M-X]^-^, where X is any chemical species other than a proton. We refer to the resulting analyte, [M±X]^±^, as an adduct.

Given that the formation of adducts is inherently related to structure,^9,21,22^ there are a number of examples in which they have been leveraged for compound characterization. For instance, in ion mobility spectrometry, sodium adduction is known to alter a molecule’s conformation in an analyte-specific manner. Adduction provides a different “view” of the same molecule, which has been exploited to maximize differences in collision cross section (CCS) values of structural isomers^21^. In proteomics, sodium adduction has been used to cleave peptides selectively at sites adjacent to specific residues, aiding in sequence determination.^23^ Alkali and other metal adducts have been particularly well-studied in the field of carbohydrate analysis^24–26^, where they have been used in collision-induced dissociation (CID) MS/MS analyses to increase analyte sensitivity, determine the anomericity and absolute stereochemical assignments of monosaccharides, and to determine the linkage positions of oligosaccharides. Here, we sought to build upon these foundational findings and the pioneering work of others^27,28^ to make a case for collecting MS/MS data on adducts in untargeted metabolomics.

A cheminformatics analysis of metadata from 1.83 million MS/MS spectral records directed us to sugar phosphates, which are challenging to identify on the basis of [M±H]^±^ alone. We demonstrate that fragmentation of sodium adducts provides complementary structural information, enabling the differentiation of isomers that could not otherwise be resolved. All of the code used for processing data and generating figures can be found at https://github.com/pattilab/Exploiting_Adduct_MSMS.

## MATERIALS AND METHODS

### Materials

LC/MS-grade water and methanol (MeOH) were purchased from MilliporeSigma. InfinityLab acetonitrile (ACN) was purchased from Agilent Technologies. Optima LC/MS ammonium formate (NH₄FA) and sodium formate (NaFA; Supelco EMSURE® ACS, Reag. Ph Eur) were purchased from Fisher Scientific and MilliporeSigma and used as mobile-phase additives. Isotopically labeled internal standards [U-¹³C] fructose 6-phosphate ([U-^13^C] F6P) and [U-^13^C] glucose 1-phosphate ([U-^13^C] G1P) were purchased from Cambridge Isotope Laboratories. Sedoheptulose 7-phosphate and myo-inositol 1-phosphate were purchased from Cayman Chemical. Fructose 1-phosphate (F1P) was purchased from Santa Cruz Biotechnology. All other standards were purchased from MilliporeSigma.

### NIST23 Substructure-Precursor Enrichment Analysis

Metadata from 1.83 million electrospray ionization/atmospheric pressure chemical ionization (ESI/APCI) MS/MS spectra across 48,763 unique compounds in the NIST23 tandem spectral library (NIST23)^29,30^ was used in this work. Most compounds contributed spectra from two or more precursor ion types (**Figure S1**). Prior to analysis, additional compound-specific metadata was retrieved from PubChem via the PubChem PUG-REST API^31–33^ by using the PubChemPy Python package^34^. The results were harmonized with the RDKit Python package^35^. Precursor ion-type annotations (6,617 unique strings) were tidied, and then assigned to 54 precursor “families” of related ions (e.g., [M+H-H_2_O]^+^ and [M-H-H_2_O]^-^ mapped to [M±H-H_2_O]^±^, multimers mapped to [nM±H]^±^, etc.) by using a fixed rule set that can be found in our GitHub repository. Families with fewer than 50 unique compounds were excluded, as was the heterogeneous group of larger (≥2 carbons) organic neutral losses. The exact mappings for each raw precursor type, as well as molecule counts for each, can be found in **SI Data 1**.

Chemical features were then generated for each compound by computing four molecular fingerprints with the scikit-fingerprints Python package ^36^ using SMILES strings as input. Chemical substructures were encoded by molecular fingerprint bits as follows: PubChem^37^ (881 bits), Laggner^38^ (307 bits), Klekota-Roth^39^ (4,860 bits), and RDKit FunctionalGroups^35^ (85 bits). These fingerprints were chosen because each bit encodes the presences of a specific, defined substructure, giving 6,133 chemically interpretable bits in total. A compound was marked positive for a precursor family if any ion in that family was observed. Rare bits (present in fewer than 10 compounds) and ubiquitous bits (more than 80% of compounds) were excluded. Each remaining bit–family pair was tested for enrichment with a one-sided hypergeometric test and p-values were adjusted by Benjamini–Hochberg FDR. In addition to p-values, we computed three complementary effect-size measures for every pair: the odds ratio (OR), lift (observed co-occurrence frequency divided by the frequency expected under independence), and the ϕ coefficient (Pearson correlation for the 2×2 contingency table of bit presence versus precursor-family presence).

The results are visualized as a heatmap (**Figure 1a**) and as a bipartite network (**Figure 1b**). Heatmap axes and network nodes are fingerprint-bit definitions and precursor families. Heatmap cells and network edges are weighted by log_10_(OR). For display, the log_10_(OR) values were linearly scaled to the range 0–1 across the pairs shown. Because each bit maps to a named functional group, only Laggner and RDKit FunctionalGroups bits were plotted. Only pairs meeting all the following criteria were shown: raw p < 0.005, Benjamini–Hochberg q < 0.05, odds ratio ≥ 1.25, lift ≥ 1.10, ϕ ≥ 0.03, and ≥ 20 compounds carrying both the bit and the family. For each precursor family and each fingerprint, the ten strongest bits were retained, ranked by a composite of ϕ and lift. The full set of results for every pair, the significant pairs, and the top 10 pairs plotted can all be found in **SI Data 2**.

**Figure 1:**
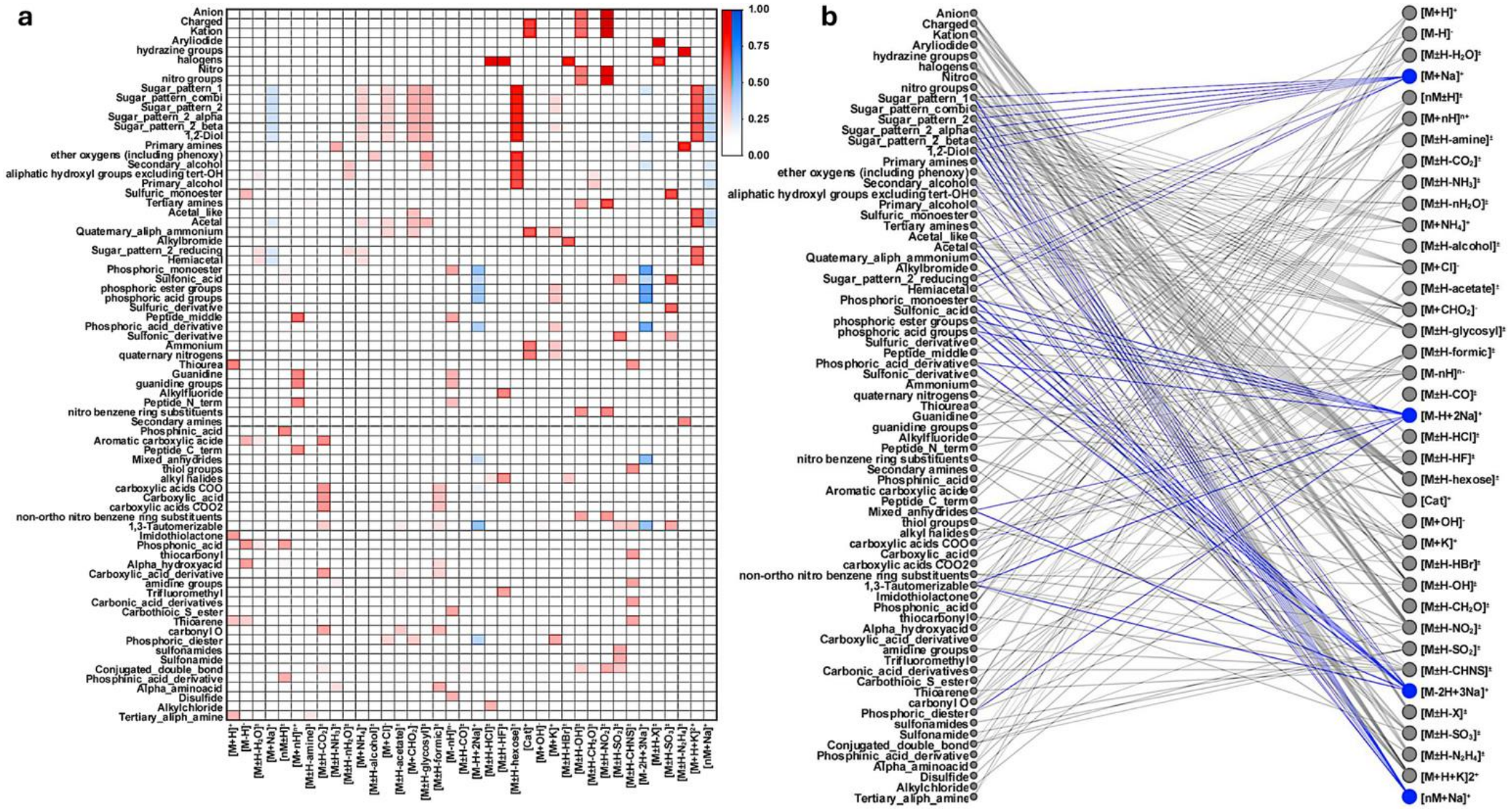
Significant NIST23 substructure-precursor ion family enrichments illustrated as (a) heatmap and (b) bipartite network. Heatmap axes and network nodes are molecular fingerprint bit definitions and precursor families. To highlight substructures that enrich for formation of sodiated precursor ions, heatmap cells or sodiated precursor nodes/edges are colored blue. Red (heatmap) or grey (network) indicates enrichment of a non-sodiated ion. Only Laggner and RDKit FunctionalGroups fingerprint bits are plotted, because each bit maps to a named and chemically readable substructure. Weighting is based on the log_10_ odd’s ratio, scaled 0-1. Weighting is represented as the intensity of the color shading on the heatmap and the width of the edge on the bipartite network. Note that different colors do not indicate any important differences in the data, other than visually highlighting sodiated ions for clarity.

### NIST23 Sugar and Sugar Phosphate MS/MS Analysis

To compare fragmentation of the same compound as different adducts, a subset of the NIST23 library containing 1,873 spectra of sugars and sugar phosphates from 39 compounds in nine formula classes and ten common precursor ion types was exported from the MS-Search program in MSP format and parsed into a Pandas DataFrame. The nine formula classes used included pentoses, hexoses, hexosamines, N-acetyl hexosamines, and the corresponding phosphates and bisphosphates. Spectra were standardized by using the matchms^40^ and ms-entropy^41^ packages, then HCD energies from Orbitrap instruments were converted to absolute energy in units of eV, as described elsewhere^42^. After removing unfragmented precursor ion from the spectra and removing spectra with less than two peaks or a collision energy >60 eV, the similarity of all pairs of spectra between identical compounds and instrument types that had |ΔCE| ≤ 2 eV and mismatched precursor types (e.g., G6P [M-H]^-^ versus G6P [M+Na]^+^) were scored by using the weighted^43^ (*m/z*, 2; intensity, 0.5) modified cosine similarity^44,45^ approach, resulting in a total of 3,751 pairs from 1,378 unique spectra across 23 different precursor combinations.

**Chart 1**. Sugar phosphate standards (**1-19**) used in this study.

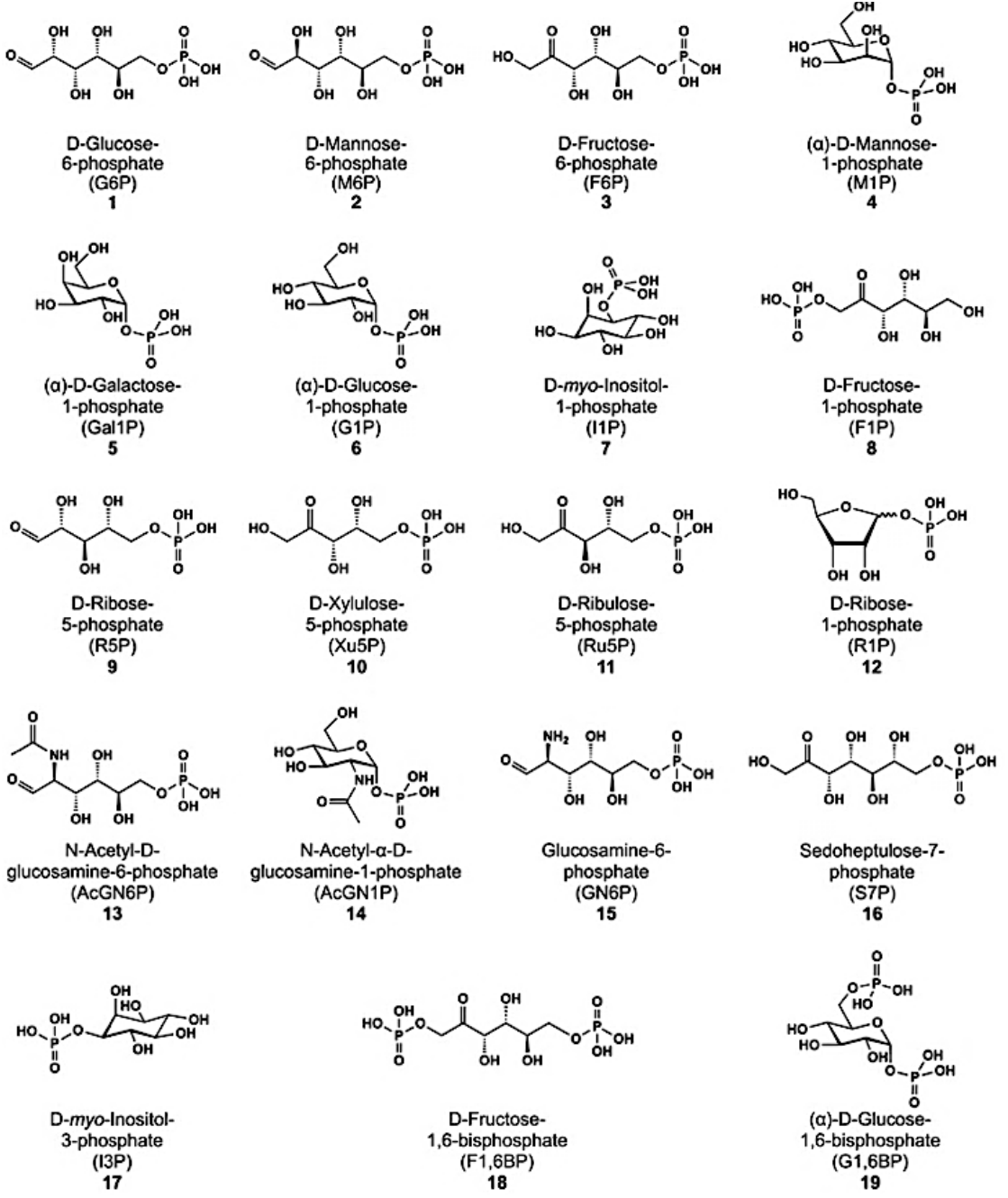

Standard solutions of authentic chemicals ***1-19*** (**Chart 1**) were prepared individually at 150 µM in neat 2:2:1 (v/v/v) ACN/MeOH/H_2_O (AMW). Next, 5 µL was separated isocratically as described below by using an Agilent 1290 Infinity III HPLC interfaced to a SciexZenoTOF 8600 mass spectrometer. Data were acquired in both polarities by using MRM-HR methods. Each method targeted 6 precursor ions of a single sugar phosphate formula, fragmenting each at collision energies (CEs) ranging from ±10V to ±60V in 5V steps. For positive mode, [M+H]^+^, [M+H-H_2_O]^+^, [M+Na]^+^, [M+NH_4_]^+^, [M-H+2Na]^+^, and [M+K]^+^ ions were targeted. For negative mode, [M-H]^-^, [M-H2O]^-^, [M+Cl]^-^, [M-2H+Na]^-^, [M+CH_2_O_2_]^-^, and [M+C_2_H_3_O_2_]^-^ ions were targeted. Additional method details can be found in **Table S2**.

Full-scan MS/MS spectra were obtained from raw data files as follows. After conversion of raw data files to mzML format, product-ion scans falling within the full width at half maximum of the corresponding precursor extracted ion chromatogram (EIC) were retained. Per-scan intensities below 1% of the base peak were zeroed. Profile spectra were merged by averaging scans along a 0.01 Da *m/z* grid (weighted by bracketing survey-scan intensity), centroided by local-maximum detection, and coalesced within 0.10 Da. Peaks greater than the precursor *m/z* and peaks below 1% of the merged base peak intensity were removed. Spectra with base-peak intensity below 3,000 counts were excluded to eliminate low-quality spectra. From here, spectra were processed and analyzed in the same way as the NIST23 sugar and sugar phosphate spectra.

### LC-MRM Method Development and Validation

Standard stock solutions of ***1-16*** were prepared in water at concentrations of 5–20 mM and then diluted in AMW, either individually, into one of three mixtures (mixtures ***A-C***), or as a master mixture (**MM**), to yield working solutions at the desired concentrations. Due to limited material, ***14*** and ***17*** were excluded from validation. For method validation, mixture components were chosen to minimize chromatographic overlap of coeluting isomers. An 11-point dilution series (40 nM - 50 µM) of *A-C* in AMW with 5 µM internal standards (final) was used for calibration (see Table S4 for complete details). Excess stock and working solutions were aliquoted and stored at -80 °C to minimize freeze-thaw cycles.

Analysis was performed on an Agilent 1290 Infinity II LC system coupled to an Agilent 6495D QqQ mass spectrometer. Additional details of acquisition parameters can be found in **Table S1**. Isocratic separation used a mixed-mode hydrophilic interaction chromatography/anion-exchange (HILIC-AEX) column (Shodex HILICpak VT-50D, 2.1 × 150 mm, 1.7 μm) with a mobile phase of 15 mM NH_4_FA and 100 µM NaFA (optional, to promote adduct formation) in 20% ACN. MRM transitions targeting [M+Na]^+^ and [M-H]^-^ ions were optimized via flow injection. The column temperature was 60 °C. Transitions (quantifiers and qualifiers) were also included for [U-¹³C] F6P and [U-¹³C] G1P internal standards, which served as surrogate standards for other analytes. Validation assessed linearity (40 fmol–50 nmol on column, R^2^ >0.99) and limits of detection (LODs) for each transition, expressed as ratios to either [U-^13^C] F6P or [U-^13^C] G1P transitions, in neat solvent.

A separation method that we previously described^46^ for the analysis of fructose 1-phosphate was initially optimized to maximize separation of hexose phosphates, then subsequently to maximize the signal intensity of sodium adducts. Flow rate, additive concentrations, column temperature, organic solvent and aqueous:organic ratio, pH, and various gradient elutions were each evaluated. Separation was ideal under highly aqueous conditions (20% ACN), where the anion exchange mode is favored. As such, separation efficiency was most affected by additive (NH_4_FA) concentration and flow rate, where analytes separate primarily by charge multiplicity, then by ionic radius with smaller ions eluting later. Compounds ***18-19*** were excluded from the separation method because of the high buffer concentrations required to elute the bisphosphorylated analytes in a timely manner under the anion exchange conditions utilized. Once conditions affecting separation were finalized (**Figure S2**), sodium adduct formation was optimized by addition of various concentrations of NaFA to the mobile phase. The optimal concentration was determined to be 100 µM, where “optimal” concentration was considered that which resulted in the highest signal of hexose phosphate [M+Na]^+^ precursor ion without affecting retention time or other elution behavior (**Figure S3**). It should be noted that, similar to previous reports ^22,47,48^, NaFA additive was not required for sodium adduct formation, but its addition did increase sensitivity of [M+Na]^+^ precursors and improve consistency across batches and sample types.

### Analysis of Mouse Tissue Extracts

Mouse tissues (liver, kidney, brain; n=5 per type) were collected from adult males. Organs were homogenized and metabolites extracted (40 µL/mg tissue) in AMW containing 5 µM of internal standards, using an Omni Bead Ruptor Elite bead meal homogenizer. Proteins were precipitated at -20 °C overnight, and the centrifuged supernatant was transferred to autosampler vials. From each extract and pooled QC sample, 10 µL of material was injected onto the column and analyzed by our validated LC-MRM method, with quantitation based on peak area ratios normalized to one of the internal standard transitions (SI Data 4). Quantifier ions for each analyte were chosen first based on selectivity, when possible, and then by signal-to-noise ratio.

## RESULTS AND DISCUSSION

### Substructures That Form Different Adducts

To leverage different precursor ion types in untargeted metabolomics, we must first understand when they form. To that end, we performed a cheminformatics analysis on 48,763 compounds in the NIST23 tandem mass spectral library to find correlations between structural motifs and the formation of specific precursor ion types. Our objective was to create a roadmap of which metabolites are most likely to produce what ions. A substructure–precursor enrichment analysis revealed associations between 55 different precursor families and structural descriptors from four different molecular fingerprints, with more than 9,000 significant enrichments identified in total (SI Data 2). A subset of these enrichments is shown in **Figure 1**. Not surprisingly, some of the strongest associations recovered known ion-formation chemistry. For instance, compounds with hydroxyl groups were associated with water loss ([M±H-nH₂O]^±^), peptides with [M+nH]^n+^, and [M]^+^ (notated as [Cat]^+^ in NIST23) with permanent cations such as quaternary ammonium groups. The same analysis also returned less obvious, yet rationalizable associations. One of these linked [M+OH]^-^, a deprotonated water adduct, to hydratable carbonyls and lactones. That assignment is consistent with a previous report of an LC/MS/MS assay for dehydroascorbic acid, a poorly ionizing lactone with two ketones, in which the [M-H+3H₂O]^-^ trihydrate was detected with approximately 10-fold greater sensitivity than the [M-H]^-^ ion^49^. In that sense, our enrichment table does not merely summarize ions already used in libraries. It flags precursors outside of conventional [M±H]^±^ ions that are worth monitoring as a complementary, or even potentially superior, source of information in untargeted metabolomics. We view our substructure-precursor enrichment analysis as a broadly useful resource for the metabolomics community. As an example, sodium and other alkali adducts are known to fragment different from [M±H]^±43,44^. While this divergence has been treated as a complication^27,28^, it can also be seen as a way to enhance structural characterization. To establish proof-of-concept that fragmentation of adducts can improve metabolite analysis in untargeted metabolomics, we searched our enrichment results for cases where sodiated ions might distinguish isomers that have historically been challenging to resolve by using [M±H]^±^.

In our results, the strongest-ranking [M+Na]^+^ associations included sugar and polyol motifs throughout: Laggner sugar-pattern bits, Klekota–Roth polyol and pyranose fragments such as CC(O)C(O)C(O)CO and OCC1OCC(O)C(O)C1O, and related 1,2-diol, acetal, and hemiacetal descriptors (odds ratios ≈ 8–12; lift ≈ 3–3.7). Phosphoric acid, phosphoric ester, and P–O PubChem bits were independently enriched and ranked highly. Sugars dominate the first of those themes, while sugar phosphates occupy their overlap. Sugar phosphates are among the most studied metabolites in biology because of their central placement across multiple key pathways including glycolysis, the pentose phosphate pathway, fructolysis, and glycogenesis^50^. Yet, because there are so many isomeric sugar phosphates with similar fragmentation patterns, they remain challenging to measure with high confidence by conventional untargeted metabolomics^51–55^. As such, sugar phosphates became the focus of our work that follows.

### Precursor-specific MS/MS Divergence

Should MS/MS analysis of additional precursor ion types enhance structural characterization beyond [M±H]^±^, their product-ion spectra must differ from those of the protonated and deprotonated compounds. To test that possibility, we assessed modified cosine similarity scores between precursor type pairs of the same sugars and sugar phosphates in the NIST23 tandem mass spectral library. In this analysis, higher *m/z* fragments corresponding to larger and more informative fragments are weighted more heavily^43^. The distributions of these scores are shown in **Figure 2a-c** and **Figure S4**. The scores diverged along both precursor pair and molecule subclass. Similar to other reports^27^, [M+H]^+^ and [M+NH_4_]^+^ were the most similar (**Figure S4g)**, where most scores were between ∼0.7-1.0. In contrast, [M+H]^+^ and [M+Na]^+^ were the least similar (**Figure 2b)**, where most scores were <0.2. Of note, both pairs were almost entirely populated by sugars, not sugar phosphates. Sugar phosphates instead appeared in pairs involving precursors that had been deprotonated and/or sodiated. The [M-H]^-^ and [M+Na]^+^ pair also showed clear spectral differences (**Figure 2c**), especially for hexose phosphates. The overall distribution was not as one-sided as [M+H]^+^ and [M+Na]^+^ (mean score of 0.19 versus 0.06) and was skewed by subclass, but the two precursor types did not produce equivalent spectra. Pentose phosphates (scores mostly ∼0.35–0.65) diverged less than the other groups, which may reflect molecule size. However, only two of the three pentose phosphates, ribulose-5-phosphate and xylulose-5-phosphate, were present as [M+Na]^+^ ions, and neither can form a furanose or pyranose ring. [M-H]^-^ and [M+NH_4_]^+^ did not recapitulate the high similarity of [M+H]^+^ and [M+NH_4_]^+^ (**Figure S4h**). Interestingly, [M+H]^+^ and [M-H]^-^ similarly spanned a wide range of scores, but underrepresentation of most subgroups limits what can be concluded from this pair.

**Figure 2:**
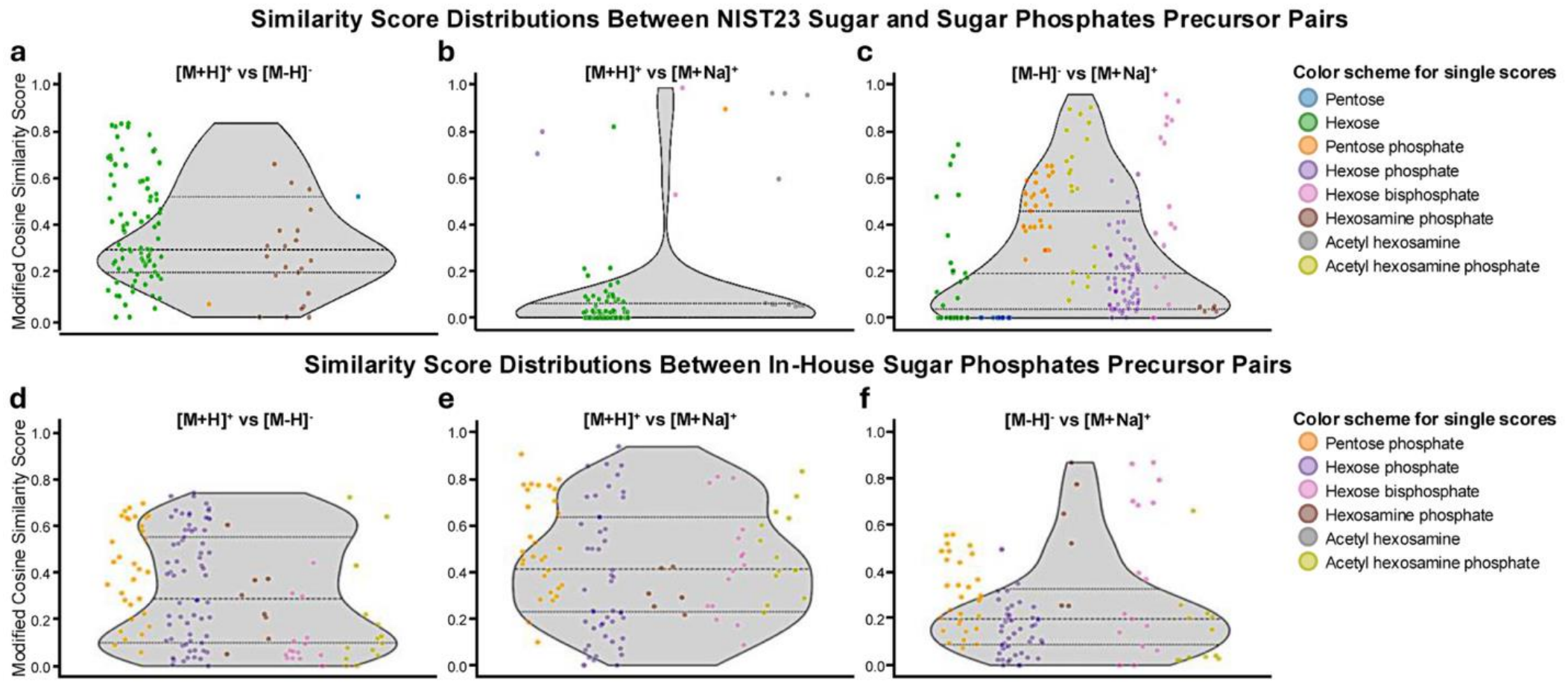
Modified cosine similarity score distributions between different precursor types of the same compound using (a-c) sugar and sugar phosphate spectra from NIST23 and (d-f) spectra acquired from sugar phosphate standards. Individual scores are overlaid and grouped by molecule sub-class to determine how specific sub-groups contribute to the overall distributions.

The near absence of [M+H]^+^ ions for sugar phosphates in the NIST23 tandem mass spectral library is consistent with a low affinity of acidic molecules for proton. Prior studies comparing fragmentation patterns of different precursor ion types have focused on same-polarity pairs, such as [M+H]^+^ and [M+Na]^+^, with cross-polarity comparisons examined less often^27,28,56–58^. Acidic, oxygen-rich compounds preferentially form both [M-H]^-^ and [M+Na]^+^ and often do not form [M+H]^+^ ions efficiently. A significant fraction of compounds forming sodium adducts may therefore be excluded from the [M+H]^+^ versus [M+Na]^+^ comparisons, and the conclusions resulting from these comparisons may not extend to [M-H]^-^ ions.

### MS/MS Specificity of Sodiated Sugar Phosphate Isomers

Having shown that [M-H]^-^ and [M+Na]^+^ ions of the same sugar phosphate produce different spectra, we next asked whether that difference is useful for distinguishing their isomers. Spectral similarity was calculated for all spectra between pairs of isomers with matching precursor ion type and collision energy (**Figure 3**; **Figure S6**). [M-H]^-^ spectra of reducing hexose phosphates were nearly identical, with most between ∼0.9–1.0. [M+Na]^+^ scores for the same isomer set were lower and more dispersed, including many intergroup pairs that [M-H]^-^ did not separate. While [M+H]^+^ spectra were successfully acquired and had a wider distribution of similarity scores than both [M-H]^-^ and [M+Na]^+^, poor sensitivity for these ions limits the applicability of the findings to biological samples where concentrations are often orders of magnitude lower than the concentrations used here and were therefore not explored further.

**Figure 3.**
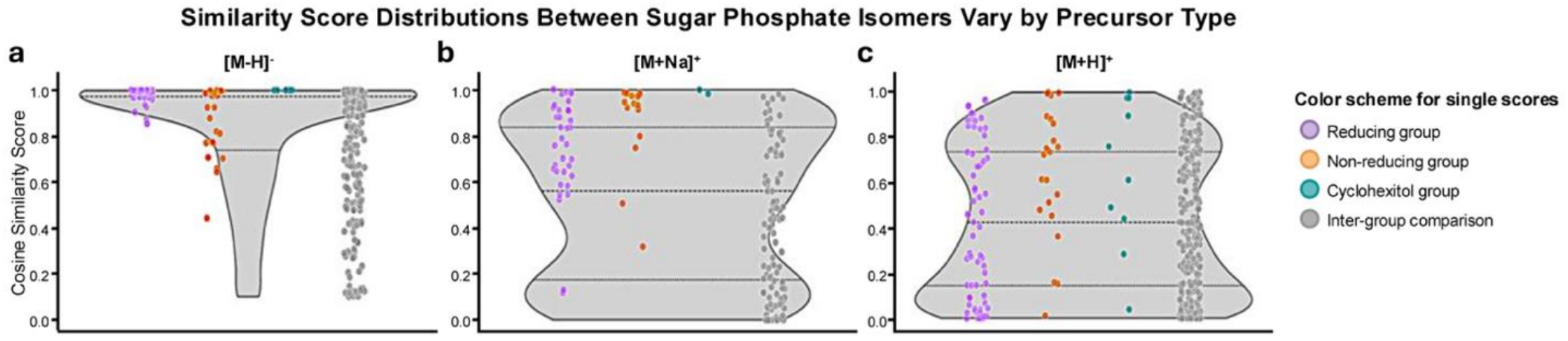
Spectral similarity score distributions for pairs of sugar phosphate structural isomers stratified by precursor ion type. Individual scores are overlaid and colored by subgroup: reducing (both spectra from reducing sugars), non-reducing (both spectra from non-reducing sugars), cyclohexitol (both spectra from inositol sugars), or inter-group (spectra from different groups). Panels ordered left to right by decreasing sensitivity: (a) [M-H]^-^, (b) [M+Na]^+^, (c) [M+H]^+^.

Trends emerged when inspecting the [M-H]^-^ and [M+Na]^+^ fragmentation patterns that explain the increased isomer specificity of sodiated sugar phosphates (**Figure 4**). First, for most structures, [M+Na]^+^ spectra have more complex spectra with a larger number of fragments. The exception to this rule is the non-reducing sugars with phosphorylation at the anomeric position, which are less complex. These structures all produce a characteristic [C_6_H_10_O_5_+Na]^+^ fragment, arising from the neutral loss of H_3_PO_4_ (at 185 *m/z* for hexose phosphates) that is absent from all the reducing sugar spectra. The reducing sugar phosphates, as well as the inositol phosphates, instead lose HPO_3_ to produce, in the case of hexose phosphates, a [C_6_H_12_O_6_+Na]^+^ fragment at 203 *m/z*. Reducing sugar phosphates such as G6P, M6P, and F6P experienced the greatest increase in MS/MS isomer specificity for [M+Na]^+^. We found that these compounds experienced cross-ring cleavages between the alpha and beta positions of the carbonyl group, which allows aldoses and ketoses in this category to be distinguished by a fragment resulting from the neutral loss of either C_2_H_4_O_2_ for aldoses or C_3_H_6_O_3_ for ketoses, enabling G6P and M6P to be distinguished from F6P, and R5P to be distinguished from Xu5P and Ru5P. While the same cross-ring fragments were observed for [M-H]^-^ ions, the relative abundance was consistently low and lacked the same aldose/ketose specificity, as can be seen in **Figure 4a** for G6P. For the hexose 6-phosphates, we identified an additional [M+Na]^+^ fragment ion at 229 *m/z* that arises from the loss of 3H_2_O. This fragment ion showed high specificity for F6P (**Figure 4d**). It could sometimes be observed for G6P in low abundance, but it is nonetheless useful for distinguishing F6P and G6P from M6P. While the loss of 3H_2_O was only observed for [M+Na]^+^ ions, the loss of a single water from hexose phosphate [M-H]^-^ ions to produce a 241 *m/z* fragment was found to be specific for G1P and Gal1P, with little to no occurrence in the [M-H]^-^ spectra of M1P or any other hexose phosphates.

**Figure 4:**
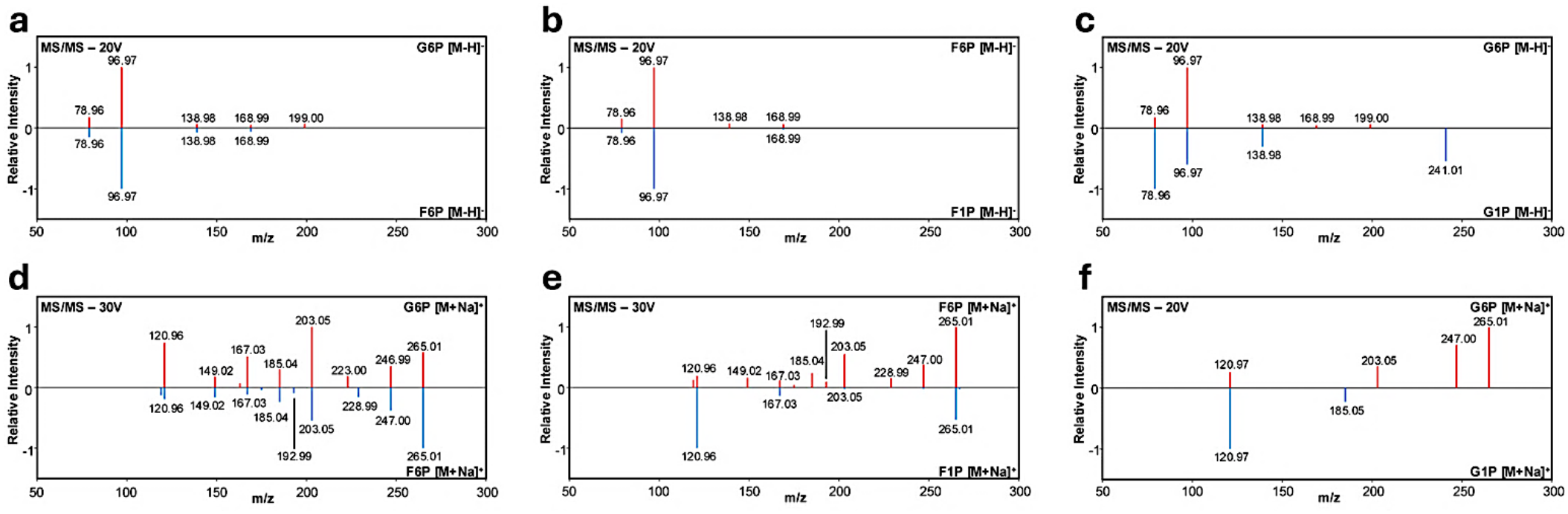
MS/MS mirror plots comparing [M-H]^-^ and [M+Na]^+^ (top and bottom rows, respectively) fragmentation patterns of three hexose phosphate isomer pairs: (a, d) G6P versus F6P, (b, e) F6P versus F1P, and (c, f) G6P versus G1P. Unfragmented precursor ion was removed from each spectrum. [M-H]^-^ spectra are dominated by [HPO_3_-H]^-^ and [H_3_PO_4_-H]^-^ fragments at 79 *m/z* and 97 *m/z*, respectively. [M+Na]^+^ spectra tend to have both a higher number of, and more informative, fragments with less overlap between isomers. Phosphate ester bonds can be cleaved to produce HPO_3_ and H_3_PO_4_ neutral losses and sodiated sugar fragments (185 *m/z* and 203 *m/z*), or cleavage of the same bonds can also produce sugar losses with [H_3_PO_4_+Na]^+^ fragments (121 *m/z*). Both precursors experience cross-ring cleavages corresponding to losses of C_n_H_2n_O_n_, but these are higher intensity with greater isomer specificity for [M+Na]^+^

### LC-MRM Method Development and Validation

The large number of sugar phosphate isomers that span central carbon metabolism creates considerable analytical challenges, even when using targeted methods. We aimed to explore whether spectral differences in the MS/MS patterns of sodiated adducts could be leveraged to design MRMs with isomer specificity for a broad panel of biologically ubiquitous sugar phosphates. First, building off of targeted methods described previously^46^, we used a mixed mode HILIC-AEX column. Compared with earlier reports, we modified the method to enable separation of the 1-phosphate and 6-phosphate isomers of glucose, fructose, and mannose, as well as four pentose phosphates (ribose 5-phosphate, ribose 1-phosphate, ribulose 5-phosphate, and xylulose 5-phosphate) and two N-acetylhexosamine phosphates (N-aceytlglucosamine-6-phosphate and N-aceytlglucosamine-1-phosphate). The improvement in chromatographic resolution was accomplished without the use of ion-pairing reagents or derivatization, but three sets of partially resolved hexose phosphate isomers persisted (***1-3***, ***4-5***, and ***6-7)***.

This provided an opportunity to leverage unique features of sodiated fragmentation patterns to differentiate sugar phosphates by MRM analysis. We found that the most effective transitions to distinguish F6P from G6P and M6P, as well as F1P, were [M+Na]^+^→[M+Na-3H_2_O]^+^ and [M+Na]^+^→[M+Na-C_3_H_6_O_3_]^+^. For the latter, the equivalent F6P transition for [M-H]^-^→[M-H-C_3_H_6_O_3_]^-^ was also monitored, but specificity was lower. Though selectivity between G6P and M6P could not be obtained, these two isomers could be resolved from F6P, as well as their 1-phosphate regioisomers, with the [M-H]^-^→[M-H-C_2_H_4_O_2_]^-^, [M+Na]^+^→[M+Na-C_2_H_4_O_2_]^+^ transitions (**Figure 5i-j**). It should be noted that, while the [M-H]^-^ transition was generally effective at eliminating signal from F6P and was modestly more sensitive than the equivalent sodium adduct transition, F6P produced signal for [M-H]^-^ that was not detected when using the [M+Na]^+^ transition. Similarly, selectivity for M6P or F1P could not be obtained by monitoring the loss of C_3_H_6_O_3_ from the [M-H]^-^ ion, but this same loss of C_3_H_6_O_3_ was not observed for the [M+Na]^+^ of M6P or F1P (**Figure 5g-h**). Detailed descriptions of each MRM transition and their selectivity can be found in **Table S3**.

Our analysis led to an MRM method for monitoring 30 sugar phosphate precursor/product ion transitions from 16 different compounds across a 30 min isocratic separation, with a total cycle time of 2.6 s (**Figure 5**). Method validation results showed high linearity for both [M-H]^-^ and [M+Na]^+^ transitions over a wide concentration range, with typical R^2^ values ≥0.996 in most cases. Every compound had at least one transition with a limit of detection (LOD) in the range of 100-850 fmol on column. In general, [M-H]^-^ transitions had higher sensitivity than [M+Na]^+^ transitions (typical values ranging from 2-8 nmol on column), but lower selectivity for individual isomers. The [M+Na]^+^→185 *m/z* transition (H_3_PO_4_ loss) for the non-reducing hexose-1-phosphates (*4-6*) was a notable exception. This transition was not only the most sensitive for these three compounds, it was also highly specific for sugars with phosphorylation at the anomeric carbon.

### Analysis of Mouse Tissue Extracts

When applied to mouse tissue, the combined use of [M+Na]^+^ and [M-H]^-^ transitions in our LC-MRM method enabled the identification and quantitation of sugar phosphate isomers with a specificity that would not have been possible by using [M-H]^-^ precursor ions alone. Selective sodium MRM transitions were complimentary to [M-H]^-^, and sometimes superior. [M+Na]^+^ adducts not only improved isomer specificity and confirmed isomer assignments absent in the [M-H]^-^ data, they also improved CVs and, in some cases, resulted in higher signal-to-noise ratio (**Figure 6**, **Table S5**). We point out that the use of [M+Na]^+^ adducts allowed I1P to be identified and quantitated in brain tissue despite coelution with G1P, which was not otherwise possible (**Figure 6i**). Quantitative values obtained from different transitions for the same sugar phosphate generally agreed well (typically within 20–50%) whenever measurable signals were present in liver, kidney, and brain, supporting overall method reliability. CV values across replicates were usually low to moderate (<15–20%) for the stronger transitions, but increased for weaker signals, tissues where abundance was low (especially brain), and regions affected by partial coelution.

**Figure 6:**
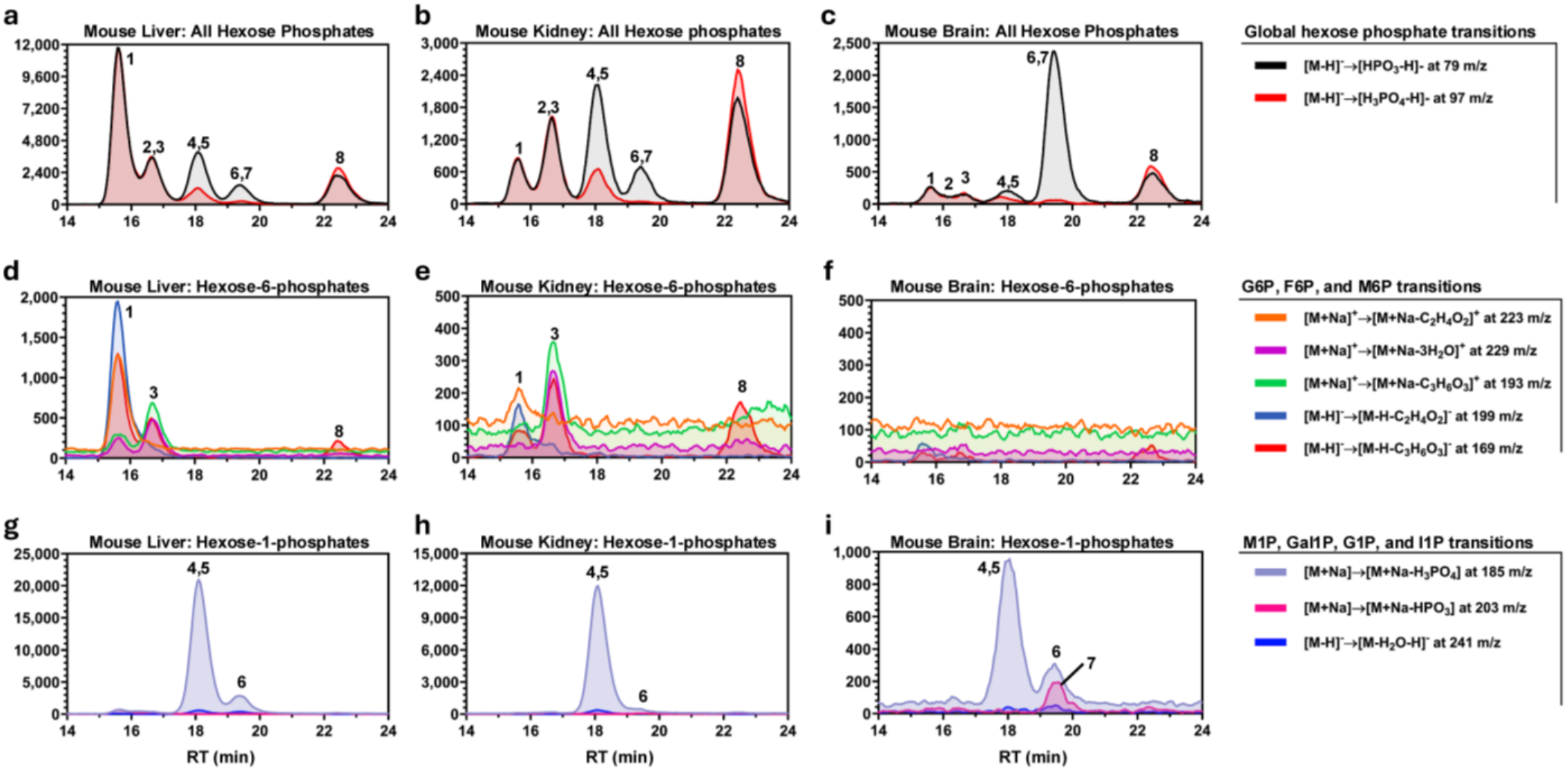
Overlaid chromatograms obtained from mouse liver (left column), kidney (middle column), and brain extracts (right column) for (a-c) standard [M-H]^-^ hexose phosphate transitions, which use phosphate-specific fragment ions at 79 *m/z* and 97 *m/z*. These are useful for global profiling of hexose phosphates but require chromatographic separation for quantitation of individual isomers. In contrast, [M-H]^-^ and [M+Na]^+^ cross-ring and 3H2O-loss transitions (d-f) are selective for reducing hexose phosphates, even when isomers coelute. Using transitions for [M+Na]+ and [M-H]- precursors with phosphate-neutral loss or water-neutral loss (g-i) are selective for non-reducing hexose phosphates. Numbers on chromatograms refer to structures shown in Chart 1.

The [M-H]^-^ transitions that produce the common phosphate product ions (*m/z* 79 and 97) are the most sensitive for most analytes and therefore provide the broadest coverage across tissues. Their main limitation is limited isomer selectivity. Several hexose phosphates coelute or partially overlap, so these transitions can experience interference that elevates variability and occasionally biases the measured levels. The [M+Na]^+^ transitions, particularly those arising from cross-ring cleavages (C_2_H_4_O_2_ or C_3_H_6_O_3_ losses) or from H_3_PO_4_ loss, are substantially more selective for specific isomers or isomer pairs. This selectivity reduces interference in coeluting regions and yields tighter CVs for the analytes they measure. Their principal weakness is lower sensitivity, which restricts their utility to tissues in which abundance is high and leaves some analytes undetected in kidney or brain.

The targeted analysis shown here demonstrates that using [M±H]^±^ together with [M+Na]^+^ is more powerful than relying on either ion type alone. The sensitive [M-H]^-^ transitions establish primary quantitative values and ensure detection across the concentration range found in tissues, while the selective [M+Na]^+^ transitions confirm identity, resolve coeluting isomers, and supply lower-variability corroboration where interference would otherwise compromise non-selective measurements. The complementary information improves both accuracy and confidence in the final quantitation results.

## CONCLUSIONS

Untargeted metabolomics datasets are typically comprised of thousands of discrete signals, each with a unique set of *m/z* and retention-time values^59^. Before attempting to assign chemical names to them, data reduction is often performed^60^. Though the exact number of signals filtered is context dependent, the same objectives are generally shared across computational pipelines. First, signals representative of chemicals that did not originate from the samples are removed by using techniques such as blank subtraction^61^. Second, redundant signals arising from the same metabolite are filtered^62^. The basic assumption is that redundant signals provide overlapping information.

The purpose of the work described here is to rethink the ways in which we approach non-biological and redundant signals in untargeted metabolomics. Rather than viewing them as a nuisance that merely create noise in the data, we consider the possibility that they can shine light on the structural identities of unknown analytes. We specifically focused on a class of redundant signals, adducts. A cheminformatics analysis of 1.83 million library spectra showed that many common substructures in metabolites form multiple types of adducts. This provides a roadmap that can potentially be exploited to improve metabolite analysis. As a proof of concept, we concentrated on one class of metabolites that are notoriously difficult to analyze, sugar phosphates. Seeing that they consistently form sodium adducts, we asked whether fragmentation of these ions could provide unique insight. Our results show that fragmentation of sodium adducts allows certain sugar phosphate isomers to be differentiated that could not otherwise be resolved by evaluating protonated and/or deprotonated ions alone.

Historically, because the total number of metabolomics signals exceeded the maximum number of MS/MS spectra that could be collected in a single experiment, tandem mass spectrometry experiments were selectively performed on those signals that were deemed to be biological and unique^17^. The idea was not to “waste” MS/MS acquisition time on contaminants or degenerate ions reporting the same information. With the recent introduction of the Orbitrap Astral^18^ and the ZenoTOF 8600^19,20^, however, MS/MS acquisition speeds are much less limiting. There is now extra capacity to collect MS/MS data on additional signals beyond those that are biological and unique. The results presented here indicate that expanding MS/MS experiments to certain classes of redundancies can enhance metabolite analysis. Further work is needed to assess whether MS/MS data on other non-biological and redundant ions will also be useful.

## ACKNOWLEDGMENTS

This work was supported by R01AG096517 (G.J.P.) from the NIH. During the preparation of this manuscript, the authors used Grok 4.7 (xAI) to assist with generating and iteratively refining analysis code. All code was extensively reviewed, modified, and validated by the authors. All text was reviewed and edited by the authors, who take full responsibility for the content of the manuscript. No AI-generated images were used.

## AUTHOR CONTRIBUTIONS

T.G. and G.J.P. designed the research. T.G. and Y.K. conceptualized and developed scripts for the enrichment analysis and computational mass spectrometry analysis. T.G. and K.C. interpreted results from computational experiments. H.Z. and A.B.G. procured mouse tissues for analysis. T.G. prepared standards and biological samples for analysis. T.G. and R.F.G. performed analytical method development; T.G. performed all other mass spectrometry experiments. T.G. and M.S.H. performed data analysis for method validation and quantitation. T.G. and G.J.P. wrote the manuscript. K.C., M.S.H., and A.B.G. contributed to revisions. All authors approved the final version of the manuscript.

