## Supporting Information for "A call to acquire MS/MS data on adducts in untargeted metabolomics: Differentiating sugar phosphates as a case study"

* **Corresponding author**: Gary J. Patti; Email: gjpattij@wustl.edu

**The Supporting Information document consists of 18 pages which contain:**

Supplementary Figures S1-S6 (p. 4-8)

Supplementary Tables S1-5 (p. 9-18)

**Supplementary Data (separate files, XLSX) contain**:

Supplementary Data 1: NIST23 precursor ion and precursor ion family information.

> Sheet 1: Mappings and observation counts for raw precursor ion type strings, tidied precursor ion type strings, and precursor ion family.
>
> Sheet 2: Binary contingency table for precursor ion observations of each unique InChIKey in the NIST23 dataset.
>
> Sheet 3: Binary contingency table for precursor family observations of each unique InChIKey in the NIST23 dataset.

Supplementary Data 2: Substructure-precursor enrichment analysis results.

> Sheet 1: Enrichment statistics for every possible substructure-precursor pair.
>
> Sheet 2: Statistically significant substructure-precursor enrichments.
>
> Sheet 3: Top 10 enrichments for each type of molecular fingerprint.

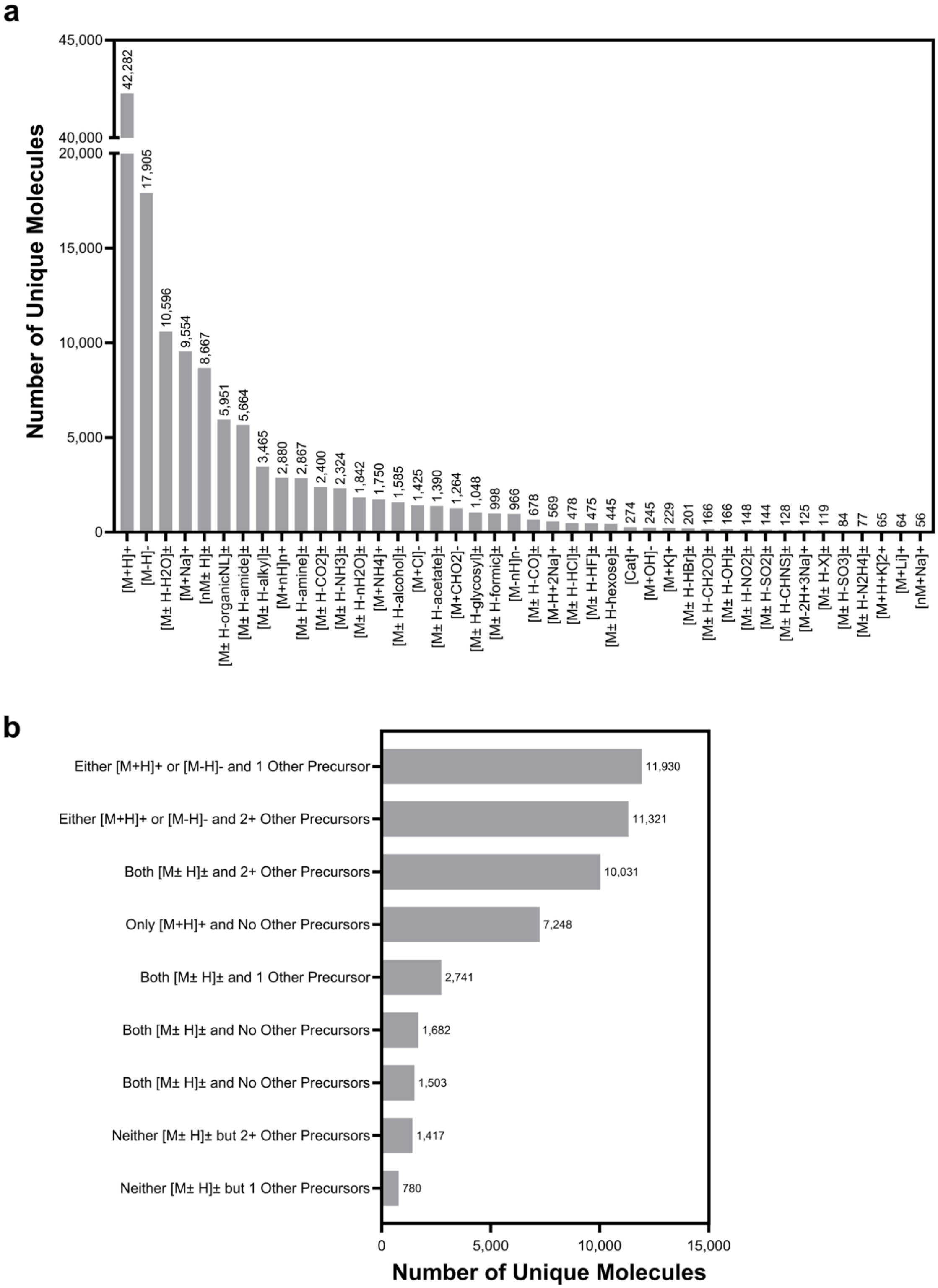

**Figure S1**. Precursor observation statistics for compounds in NIST23. The number of times (**a**) an individual precursor family was observed for a molecule, and (**b**) different combinations of observed precursor types for individual compounds. Most molecules have more than one type of precursor ion besides $[M+H]^+$ or $[M-H]^-$.

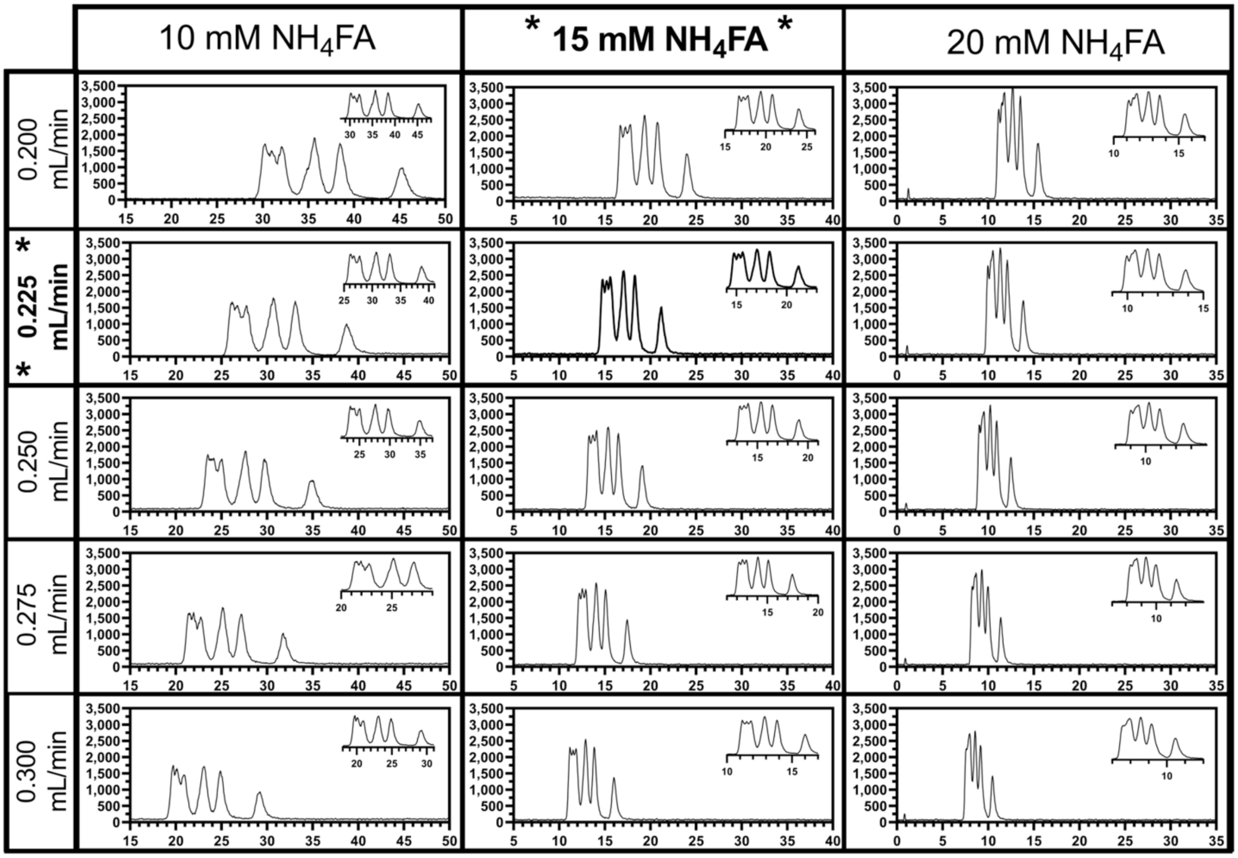

**Figure S2**. Chromatography method development results for optimization of flow rate and ammonium formate ($NH_4FA$) concentration. Optimization was performed on an Agilent 6495D QqQ mass spectrometer. Shown is the hexose phosphate $[M-H]^- \rightarrow [HPO_3-H]^-$ MRM chromatogram (259 *m/z*→79 *m/z*) obtained from a 15 µM hexose phosphate master mix. The best balance between separation, sensitivity, and run time for hexose phosphates was obtained with 15 mM $NH_4FA$ and a flow rate of 0.225 mL/min.

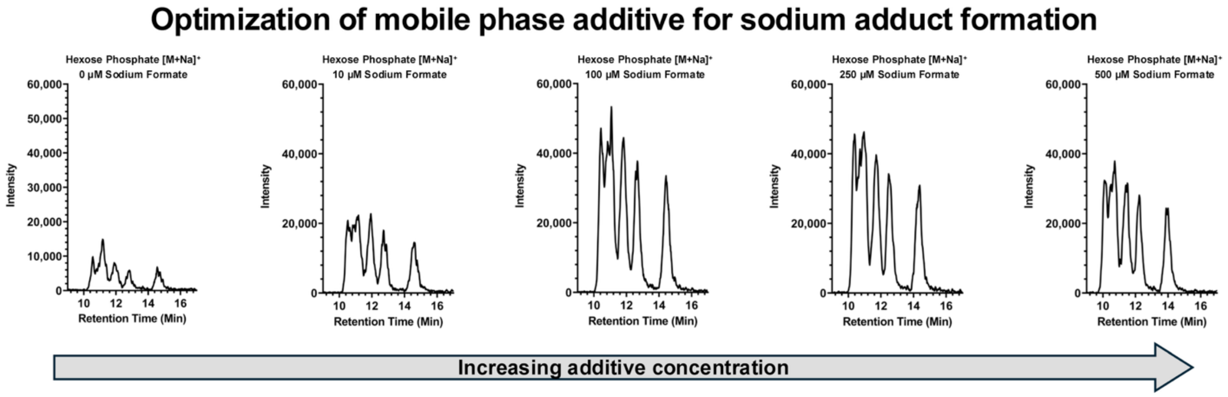

**Figure S3**. Optimization of sodium formate additive concentration for promoting the formation of hexose phosphate $[M+Na]^+$ precursor ions. Optimization was performed on an Agilent 6454 Q-TOF mass spectrometer by using the separation method described in the main text. Shown is the hexose phosphate $[M+Na]^+$ extracted ion chromatogram (283.0189 *m/z*) obtained from a 15 µM hexose phosphate master mix of ***1-8*** at various concentrations of sodium formate added to the mobile phase. The highest sensitivity was obtained with 100 µM. Higher concentrations began to shift the elution times forward.

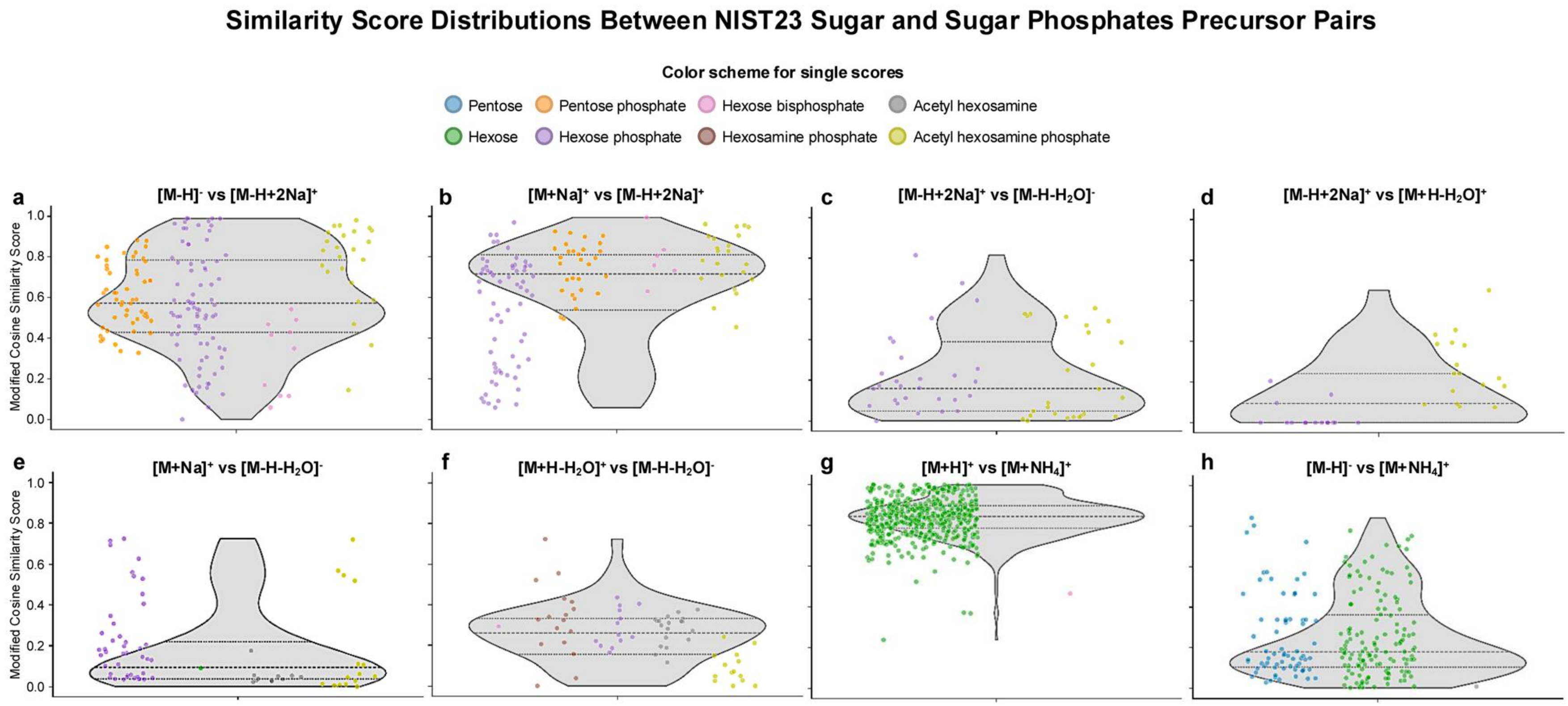

**Figure S4**. Additional similarity score distributions between precursor pairs of NIST23 sugar and sugar phosphate spectra where compounds are the same, but precursor types differ. Individual scores are overlaid and grouped by molecule sub-class to determine how specific sub-groups contribute to the overall distributions. Scores and distributions are calculated and plotted as described in the main text for Figure 2.

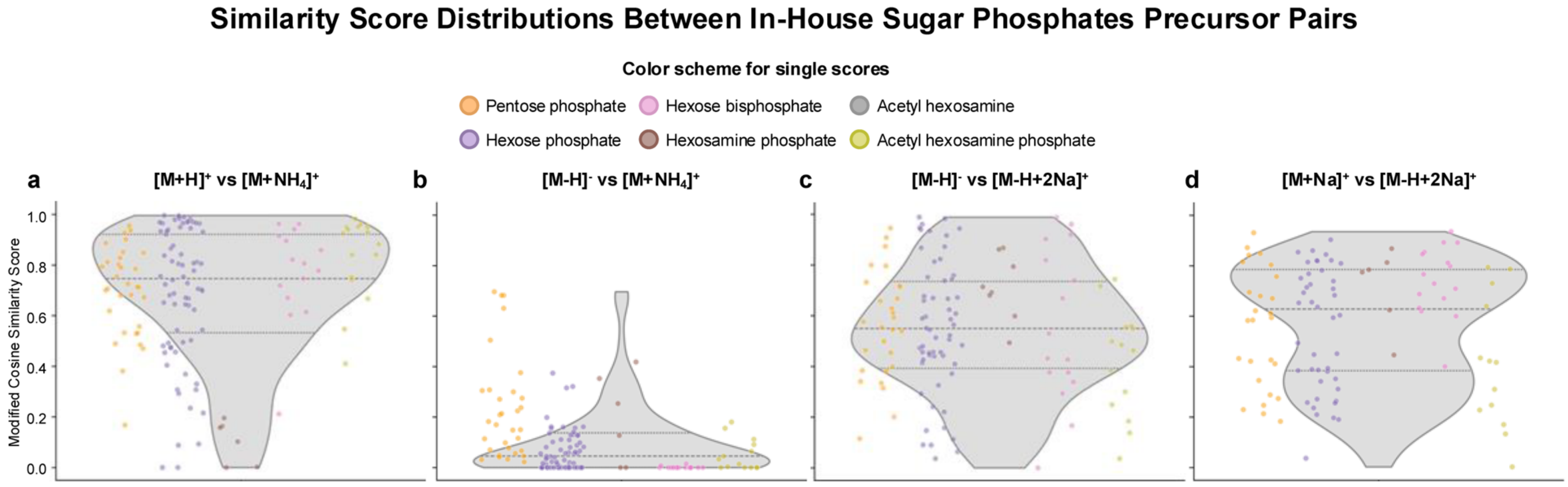

**Figure S5**. Additional similarity score distributions between precursor pairs of experimentally acquired sugar phosphate spectra from standards where compounds are the same, but precursor types differ. Individual scores are overlaid and grouped by molecule sub-class to determine how specific sub-groups contribute to the overall distributions. Scores and distributions are calculated and plotted as described in the main text for Figure 2.

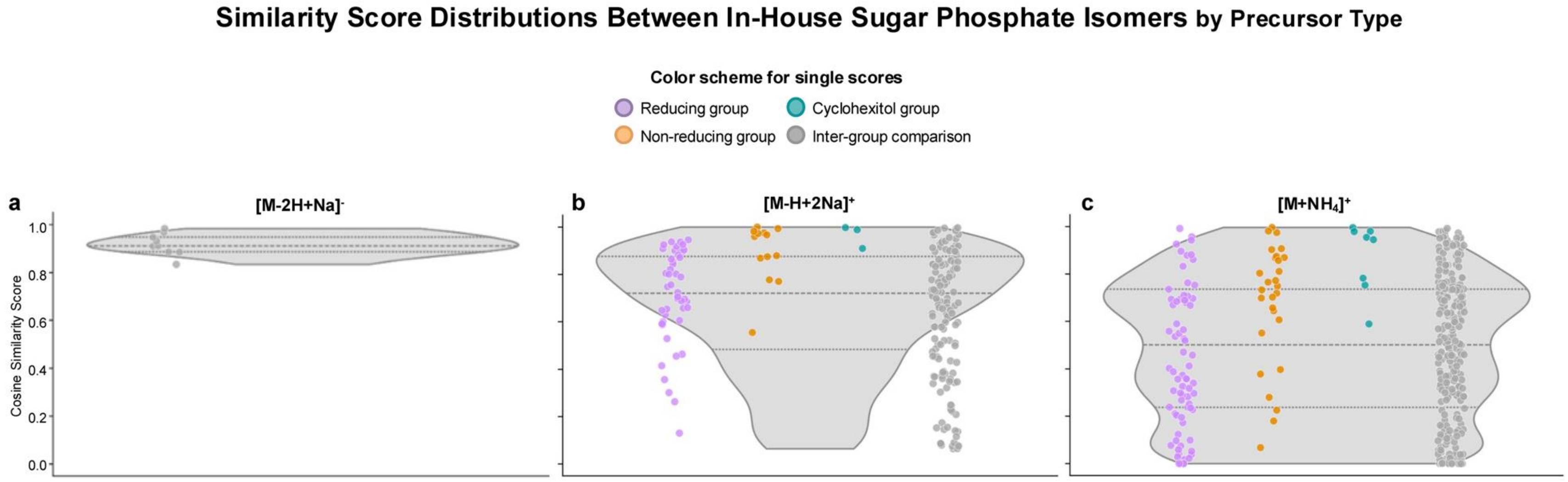

**Figure S6(a-c)**. Additional spectral similarity score distributions for pairs of sugar phosphate structural isomers stratified by precursor ion type. Individual scores are overlaid and colored by subgroup. For the reducing group, the two spectra being compared are from reducing sugars. For the non-reducing group, the two spectra being compared are from non-reducing sugars. For the cyclohexitol group, the two spectra being compared are from inositol sugars. For the inter-group comparison, spectra are from different groups. Scores and distributions are calculated and plotted as described in the main text for Figure 3.

**Table S1**. Agilent 6495D MRM method acquisition parameters. Additional method details are noted below the table.

| Compound name | Compound formula | ISTD? | Precursor m/z | Product m/z | Dwell (ms) | CE (V) | Polarity |
|---|---|---|---|---|---|---|---|
| Acetyl hexosamine phosphate [M-H] | $C8H16NO9P$ | FALSE | 300.1 | 79 | 50 | 55 | Negative |
| Acetyl hexosamine phosphate [M-H] | $C8H16NO9P$ | FALSE | 300.1 | 97 | 50 | 18 | Negative |
| Hexosamine phosphate [M-H] | $C6H14NO8P$ | FALSE | 258 | 97 | 50 | 18 | Negative |
| Hexosamine phosphate [M-H] | $C6H14NO8P$ | FALSE | 258 | 199 | 20 | 9 | Negative |
| Hexose phosphate [M+Na] | $C6H13O9P$ | FALSE | 283 | 185 | 100 | 9 | Positive |
| Hexose phosphate [M+Na] | $C6H13O9P$ | FALSE | 283 | 193 | 100 | 18 | Positive |
| Hexose phosphate [M+Na] | $C6H13O9P$ | FALSE | 283 | 223 | 100 | 21 | Positive |
| Hexose phosphate [M+Na] | $C6H13O9P$ | FALSE | 283 | 229 | 100 | 21 | Positive |
| Hexose phosphate [M6+Na] | $C6H13O9P$ | TRUE | 289 | 191 | 100 | 9 | Positive |
| Hexose phosphate [M6+Na] | $C6H13O9P$ | TRUE | 289 | 196 | 100 | 21 | Positive |
| Hexose phosphate [M6+Na] | $C6H13O9P$ | TRUE | 289 | 235 | 100 | 21 | Positive |
| Hexose phosphate [M6-H] | $C6H13O9P$ | TRUE | 265 | 79 | 100 | 45 | Negative |
| Hexose phosphate [M6-H] | $C6H13O9P$ | TRUE | 265 | 97 | 100 | 18 | Negative |
| Hexose phosphate [M6-H] | $C6H13O9P$ | TRUE | 265 | 172 | 50 | 9 | Negative |
| Hexose phosphate [M6-H] | $C6H13O9P$ | TRUE | 265 | 204 | 100 | 9 | Negative |
| Hexose phosphate [M6-H] | $C6H13O9P$ | TRUE | 265 | 247 | 100 | 12 | Negative |
| Hexose phosphate [M-H] | $C6H13O9P$ | FALSE | 259 | 79 | 100 | 45 | Negative |
| Hexose phosphate [M-H] | $C6H13O9P$ | FALSE | 259 | 97 | 100 | 18 | Negative |
| Hexose phosphate [M-H] | $C6H13O9P$ | FALSE | 259 | 169 | 100 | 9 | Negative |
| Hexose phosphate [M-H] | $C6H13O9P$ | FALSE | 259 | 199 | 100 | 9 | Negative |
| Hexose phosphate [M-H] | $C6H13O9P$ | FALSE | 259 | 241 | 100 | 12 | Negative |
| Hexose phosphate [M-H] | $C6H13O9P$ | FALSE | 283 | 203 | 50 | 27 | Positive |
| Pentose phosphate [M+Na] | $C5H11O8P$ | FALSE | 253 | 119 | 100 | 11 | Positive |
| Pentose phosphate [M+Na] | $C5H11O8P$ | FALSE | 253 | 163 | 100 | 13 | Positive |
| Pentose phosphate [M-H] | $C5H11O8P$ | FALSE | 229 | 79 | 100 | 40 | Negative |
| Pentose phosphate [M-H] | $C5H11O8P$ | FALSE | 229 | 97 | 100 | 12 | Negative |
| Sedoheptulose-7-phosphate [M-H] | $C7H15O10P$ | FALSE | 289 | 79 | 50 | 60 | Negative |
| Sedoheptulose-7-phosphate [M-H] | $C7H15O10P$ | FALSE | 289 | 97 | 50 | 21 | Negative |
| Triose phosphate [M-H] | $C3H7O7P$ | FALSE | 169 | 79 | 50 | 40 | Negative |
| Triose phosphate [M-H] | $C3H7O7P$ | FALSE | 169 | 97 | 50 | 10 | Negative |

**Global method parameters**: Detector gain factor (+/-), 7; Gas Flow, 13.0 L/min; Nebulizer, 25.0 psi; Sheath Gas Flow, 8.0 L/min; Gas Temperature, 280˚C; Sheath Gas Temperature, 400˚C; Capillary Voltage (+/-), 5500V; MS1 res, Unit; MS2 res, Unit; CAV, 5V; iFunnel mode, Standard.

**Table S2**. Parameters for Sciex ZenoTOF 8600 MRM-HR methods.

**TOFMS Parameters**

| TOFMS Parameter | Positive Mode | Negative Mode |
| --- | --- | --- |
| Scan Type | MS/MS | MS/MS |
| Curtain Gas (psi) | 40 | 40 |
| CAD Gas | 40 | 40 |
| Ion Source Gas 1 (psi) | 40 | 40 |
| Ion Source Gas 2 (psi) | 40 | 40 |
| Source Temperature (˚C) | 360 | 360 |
| Spray Voltage (V) | 5500 | -4500 |
| TOFMS Scan Range (m/z) | 50-1000 | 50-1000 |
| TOFMS Accumulation Time (s) | 0.125 | 0.125 |

**TOFMSMS Parameters and Scheduled Experiments**

| TOFMSMS Parameter | Positive Mode | Negative Mode |
| --- | --- | --- |
| Scan Range (m/z) | 50–500 | 50–500 |
| Accumulation Time (s) | 0.100 | 0.100 |
| Q1 Resolution | Unit | Unit |
| Collision Energy | 50 | 50 |
| Scan Range (m/z) | 50-500 | 50-500 |
| Accumulation Time (s) | 0.100 | 0.100 |
| Zero Pulsing Threshold (cps) | $2 \times 10^6$ | $2 \times 10^6$ |
| Experiment 2 (Precursor / CE) | [M+H-H2O]+ / 10V | [M-H-H2O]- / -10V |
| Experiment 3 (Precursor / CE) | [M+H-H2O]+ / 15V | [M-H-H2O]- / -15V |
| Experiment 4 (Precursor / CE) | [M+H-H2O]+ / 20V | [M-H-H2O]- / -20V |
| Experiment 5 (Precursor / CE) | [M+H-H2O]+ / 25V | [M-H-H2O]- / -25V |
| Experiment 6 (Precursor / CE) | [M+H-H2O]+ / 30V | [M-H-H2O]- / -30V |
| Experiment 7 (Precursor / CE) | [M+H-H2O]+ / 35V | [M-H-H2O]- / -35V |
| Experiment 8 (Precursor / CE) | [M+H-H2O]+ / 40V | [M-H-H2O]- / -40V |
| Experiment 9 (Precursor / CE) | [M+H-H2O]+ / 45V | [M-H-H2O]- / -45V |
| Experiment 10 (Precursor / CE) | [M+H-H2O]+ / 50V | [M-H-H2O]- / -50V |
| Experiment 11 (Precursor / CE) | [M+H-H2O]+ / 55V | [M-H-H2O]- / -55V |
| Experiment 12 (Precursor / CE) | [M+H-H2O]+ / 60V | [M-H-H2O]- / -60V |
| Experiment 13 (Precursor / CE) | [M+H]+ / 10V | [M-H]- / -10V |
| Experiment 14 (Precursor / CE) | [M+H]+ / 15V | [M-H]- / -15V |
| Experiment 15 (Precursor / CE) | [M+H]+ / 20V | [M-H]- / -20V |
| Experiment 16 (Precursor / CE) | [M+H]+ / 25V | [M-H]- / -25V |
| Experiment 17 (Precursor / CE) | [M+H]+ / 30V | [M-H]- / -30V |
| Experiment 18 (Precursor / CE) | [M+H]+ / 35V | [M-H]- / -35V |
| Experiment 19 (Precursor / CE) | [M+H]+ / 40V | [M-H]- / -40V |

| TOFMSMS Parameter | Positive Mode | Negative Mode |
| --- | --- | --- |
| Experiment 20 (Precursor / CE) | [M+H]+ / 45V | [M-H]- / -45V |
| Experiment 21 (Precursor / CE) | [M+H]+ / 50V | [M-H]- / -50V |
| Experiment 22 (Precursor / CE) | [M+H]+ / 55V | [M-H]- / -55V |
| Experiment 23 (Precursor / CE) | [M+H]+ / 60V | [M-H]- / -60V |
| Experiment 24 (Precursor / CE) | [M+Na]+ / 10V | [M+Na-2H]- / -10V |
| Experiment 25 (Precursor / CE) | [M+Na]+ / 15V | [M+Na-2H]- / -15V |
| Experiment 26 (Precursor / CE) | [M+Na]+ / 20V | [M+Na-2H]- / -20V |
| Experiment 27 (Precursor / CE) | [M+Na]+ / 25V | [M+Na-2H]- / -25V |
| Experiment 28 (Precursor / CE) | [M+Na]+ / 30V | [M+Na-2H]- / -30V |
| Experiment 29 (Precursor / CE) | [M+Na]+ / 35V | [M+Na-2H]- / -35V |
| Experiment 30 (Precursor / CE) | [M+Na]+ / 40V | [M+Na-2H]- / -40V |
| Experiment 31 (Precursor / CE) | [M+Na]+ / 45V | [M+Na-2H]- / -45V |
| Experiment 32 (Precursor / CE) | [M+Na]+ / 50V | [M+Na-2H]- / -50V |
| Experiment 33 (Precursor / CE) | [M+Na]+ / 55V | [M+Na-2H]- / -55V |
| Experiment 34 (Precursor / CE) | [M+Na]+ / 60V | [M+Na-2H]- / -60V |
| Experiment 35 (Precursor / CE) | [M+NH4]+ / 10V | [M+FA-H]- / -10V |
| Experiment 36 (Precursor / CE) | [M+NH4]+ / 15V | [M+FA-H]- / -15V |
| Experiment 37 (Precursor / CE) | [M+NH4]+ / 20V | [M+FA-H]- / -20V |
| Experiment 38 (Precursor / CE) | [M+NH4]+ / 25V | [M+FA-H]- / -25V |
| Experiment 39 (Precursor / CE) | [M+NH4]+ / 30V | [M+FA-H]- / -30V |
| Experiment 40 (Precursor / CE) | [M+NH4]+ / 35V | [M+FA-H]- / -35V |
| Experiment 41 (Precursor / CE) | [M+NH4]+ / 40V | [M+FA-H]- / -40V |
| Experiment 42 (Precursor / CE) | [M+NH4]+ / 45V | [M+FA-H]- / -45V |
| Experiment 43 (Precursor / CE) | [M+NH4]+ / 50V | [M+FA-H]- / -50V |
| Experiment 44 (Precursor / CE) | [M+NH4]+ / 55V | [M+FA-H]- / -55V |
| Experiment 45 (Precursor / CE) | [M+NH4]+ / 60V | [M+FA-H]- / -60V |
| Experiment 46 (Precursor / CE) | [M-H+2Na]+ / 10V | [M+Cl]- / -10V |
| Experiment 47 (Precursor / CE) | [M-H+2Na]+ / 15V | [M+Cl]- / -15V |
| Experiment 48 (Precursor / CE) | [M-H+2Na]+ / 20V | [M+Cl]- / -20V |
| Experiment 49 (Precursor / CE) | [M-H+2Na]+ / 25V | [M+Cl]- / -25V |
| Experiment 50 (Precursor / CE) | [M-H+2Na]+ / 30V | [M+Cl]- / -30V |
| Experiment 51 (Precursor / CE) | [M-H+2Na]+ / 35V | [M+Cl]- / -35V |
| Experiment 52 (Precursor / CE) | [M-H+2Na]+ / 40V | [M+Cl]- / -40V |
| Experiment 53 (Precursor / CE) | [M-H+2Na]+ / 45V | [M+Cl]- / -45V |
| Experiment 54 (Precursor / CE) | [M-H+2Na]+ / 50V | [M+Cl]- / -50V |
| Experiment 55 (Precursor / CE) | [M-H+2Na]+ / 55V | [M+Cl]- / -55V |
| Experiment 56 (Precursor / CE) | [M-H+2Na]+ / 60V | [M+Cl]- / -60V |
| Experiment 57 (Precursor / CE) | [M+K]+ / 10V | [M+Ac-H]- / -10V |

| TOFMSMS Parameter | Positive Mode | Negative Mode |
| --- | --- | --- |
| Experiment 58 (Precursor / CE) | [M+K]+ / 15V | [M+Ac-H]- / -15V |
| Experiment 59 (Precursor / CE) | [M+K]+ / 20V | [M+Ac-H]- / -20V |
| Experiment 60 (Precursor / CE) | [M+K]+ / 25V | [M+Ac-H]- / -25V |
| Experiment 61 (Precursor / CE) | [M+K]+ / 30V | [M+Ac-H]- / -30V |
| Experiment 62 (Precursor / CE) | [M+K]+ / 35V | [M+Ac-H]- / -35V |
| Experiment 63 (Precursor / CE) | [M+K]+ / 40V | [M+Ac-H]- / -40V |
| Experiment 64 (Precursor / CE) | [M+K]+ / 45V | [M+Ac-H]- / -45V |
| Experiment 65 (Precursor / CE) | [M+K]+ / 50V | [M+Ac-H]- / -50V |
| Experiment 66 (Precursor / CE) | [M+K]+ / 55V | [M+Ac-H]- / -55V |
| Experiment 67 (Precursor / CE) | [M+K] / 60V | [M+Ac-H]- / -60V |

**Notes:** Only one formula (based on compound class, such as “hexose phosphate”) is targeted in a single method. The following compound classes were targeted in separate methods: Hexose phosphate, $C_6H_{13}O_9P$; Pentose phosphate, $C_5H_{11}O_7P$; Septose phosphate, $C_7H_{15}O_{11}P$; Acetyl hexosamine phosphate, $C_8H_{16}NO_9P$, Hexosamine phosphate, $C_6H_{14}NO_8P$; Hexose bisphosphate, $C_6H_{14}O_{11}P_2$.

**Table S3**. Description of MRM transitions and their selectivity for specific analytes.

| Analyte Group | Transition Name | Precursor Adduct | Neutral Loss | Product Ion | Precursor m/z | Product m/z | Primary Selectivity | Minor Selectivity | No Selectivity | Comments |
|---|---|---|---|---|---|---|---|---|---|---|
| Hexose phosphates | $[M-H]^- \rightarrow [HPO_3-H]^-$ | $[M-H]^-$ | $C_6H_{12}O_6$ | $[HPO_3-H]^-$ | 259 | 79 | *1-8* | - | - | Response factor roughly equivalent for all analytes. More interferences than $[M-H]^- \rightarrow [H_3PO_4-H]^-$ transition. |
| Hexose phosphates | $[M-H]^- \rightarrow [H_3PO_4-H]^-$ | $[M-H]^-$ | $C_6H_{10}O_5$ | $[H_3PO_4-H]^-$ | 259 | 97 | *1-6, 8* | - | *7* | No anomeric phosphate: $[HPO_3-H]^-$ signal ≈ $[H_3PO_4-H]^-$ signal.<br>Anomeric phosphate: $[HPO_3-H]^-$ signal > $[H_3PO_4-H]^-$ signal. |
| Hexose phosphates | $[M+Na]^+ \rightarrow [M+Na-3H_2O]^+$ | $[M+Na]^+$ | $3H_2O$ | $[C_6H_7O_6P+Na]^+$ | 283 | 229 | *3* | *1* | *2, 4-8* | Highly selective for F6P. Modest response for G6P, but typically not problematic even when $c_{G6P} >> c_{F6P}$ due to chromatographic separation. |
| Hexose phosphates | $[M-H]^- \rightarrow [M-H-C_3H_6O_3]^-$ | $[M-H]^-$ | $C_3H_6O_3$ | $[C_3H_7O_6P-H]^-$ | 259 | 169 | *1-3, 8* | - | *4-7* | Primarily selective for F6P and G6P, but M6P and F1P have ~50% of the relative signal intensity. G6P and F6P intensity not as high as the $[M+Na]^+ \rightarrow [M+Na-C_3H_6O_3]^+$ transition. |
| Hexose phosphates | $[M+Na]^+ \rightarrow [M+Na-C_3H_6O_3]^+$ | $[M+Na]^+$ | $C_3H_6O_3$ | $[C_3H_7O_6P+Na]^+$ | 283 | 193 | *3* | *7* | *2, 4-8* | Highly selective for F6P; more sensitive than the $[M+Na]^+ \rightarrow [M+Na-3H_2O]^+$ and $[M-H]^- \rightarrow [M-H-C_3H_6O_3]^-$ transitions. Some signal observed for G6P, but typically not problematic even when $c_{G6P} >> c_{F6P}$ due to chromatographic separation. |
| Hexose phosphates | $[M-H]^- \rightarrow [M-H-C_2H_4O_2]^-$ | $[M-H]^-$ | $C_2H_4O_2$ | $[C_4H_9O_7P-H]^-$ | 259 | 199 | *1-2* | *3* | *4-8* | Primarily selective for M6P and G6P, but modest signal for F6P observed that is problematic if $c_{F6P} >> c_{M6P}$ due to insufficient chromatographic separation. Signal intensity for M6P and G6P is ~2x greater than the $[M+Na]^+ \rightarrow [M+Na-C_2H_4O_2]^+$ transition. |
| Hexose phosphates | $[M+Na]^+ \rightarrow [M+Na-C_2H_4O_2]^+$ | $[M+Na]^+$ | $C_2H_4O_2$ | $[C_4H_9O_7P+Na]^+$ | 283 | 223 | *1-2* | - | *3-8* | The transition with the greatest selectivity for M6P and G6P, with no signal observed F6P or any other hexose phosphates. Signal intensity for M6P and G6P is 50% lower than the $[M-H]^- \rightarrow [M-H-C_2H_4O_2]^-$ transition. |
| Hexose phosphates | $[M+Na]^+ \rightarrow [M+Na-H_3PO_4]^+$ | $[M+Na]^+$ | $H_3PO_4$ | $[C_6H_{10}O_5+Na]^+$ | 283 | 185 | *4-6* | *1-3* | *8* | Valuable transition for determining phosphate localization - sugars with anomeric phosphate produce intense signal. Though G6P, M6P, and F6P produce modest signal, it is orders of magnitude lower than if phosphate is at anomeric position. No signal observed for F1P. Gal1P signal intensity ~3X greater than M1P or G1P. |
| Hexose phosphates | $[M-H]^- \rightarrow [M-H-H_2O]^-$ | $[M-H]^-$ | $H_2O$ | $[C_6H_{11}O_8P-H]^-$ | 259 | 241 | *5-6* | - | *1-4, 7-8* | Distinguishes Gal1P from M1P. |
| Hexose phosphates | $[M+Na]^+ \rightarrow [M+Na-HPO_3]^+$ | $[M+Na]^+$ | $HPO_3$ | $[C_6H_{12}O_6+Na]^+$ | 283 | 203 | *1-3, 7-8* | - | *4-6* | Distinguishes I1P from co-eluting G1P. |
| Pentose phosphates | $[M-H]^- \rightarrow [HPO_3-H]^-$ | $[M-H]^-$ | $C_5H_{10}O_5$ | $[HPO_3-H]^-$ | 229 | 79 | *9-12* | *16* | - | S7P $[M-H]^- \rightarrow [M-H-C_2H_4O_2]^-$ in-source fragment interferes. More interferences than $[M-H]^- \rightarrow [H_3PO_4-H]^-$ transition. |
| Pentose phosphates | $[M-H]^- \rightarrow [H_3PO_4-H]^-$ | $[M-H]^-$ | $C_5H_8O_4$ | $[H_3PO_4-H]^-$ | 229 | 97 | *9-12* | - | - | No anomeric phosphate: $[HPO_3-H]^-$ signal ≈ $[H_3PO_4-H]^-$ signal.<br>Anomeric phosphate: $[HPO_3-H]^-$ signal > $[H_3PO_4-H]^-$ signal. |
| Pentose phosphates | $[M+Na]^+ \rightarrow [M+Na-3H_2O-HPO_3]^+$ | $[M+Na]^+$ | $H_7O_4P$ | $[C_5H_4O_2+Na]^+$ | 283 | 119 | *9* | - | *10-12* | The R5P $[M-H]^{--} \rightarrow [HPO_3]^-$ not observed for this transition. |
| Pentose phosphates | $[M+Na]^+ \rightarrow [M+Na-C_3H_6O_3]^+$ | $[M+Na]^+$ | $C_3H_6O_3$ | $[C_2H_5O_5P+Na]^+$ | 283 | 163 | *10-11* | - | *9, 12* | Highly selective for F6P; more sensitive than the $[M+Na]^+ \rightarrow [M+Na-3H_2O]^+$ and $[M-H]^- \rightarrow [M-H-C_3H_6O_3]^-$ transitions. |
| *N*-Acetyl Hexosamine Phosphates | $[M-H]^- \rightarrow [HPO_3-H]^-$ | $[M-H]^-$ | $C_8H_{15}NO_6$ | $[HPO_3-H]^-$ | 300 | 79 | *13-14* | | | Response factor roughly equivalent for all analytes. More interferences than $[M-H]^- \rightarrow [H_3PO_4-H]^-$ transition. |
| *N*-Acetyl Hexosamine phosphates | $[M-H]^- \rightarrow [H_3PO_4-H]^-$ | $[M-H]^-$ | $C_8H_{13}NO_5$ | $[H_3PO_4-H]^-$ | 300 | 97 | *13-14* | | | No anomeric phosphate: $[HPO_3-H]^-$ signal ≈ $[H_3PO_4-H]^-$ signal.<br>Anomeric phosphate: $[HPO_3-H]^-$ signal > $[H_3PO_4-H]^-$ signal. |
| Hexosamine phosphates | $[M-H]^- \rightarrow [H_3PO_4-H]^-$ | $[M-H]^-$ | $C_6H_{11}NO_4$ | $[H_3PO_4-H]^-$ | 258 | 97 | *15* | - | | No anomeric phosphate: $[HPO_3-H]^-$ signal ≈ $[H_3PO_4-H]^-$ signal.<br>Anomeric phosphate: $[HPO_3-H]^-$ signal > $[H_3PO_4-H]^-$ signal. |
| Hexosamine phosphates | $[M-H]^- \rightarrow [C_4H_9O_7P-H]^-$ | $[M-H]^-$ | $C_2H_5NO$ | $[C_4H_9O_7P-H]^-$ | 258 | 199 | *15* | - | | Identical fragmentation mechanism as G6P $[M-H]^- \rightarrow [M-H-C_2H_4O_2]^-$ |
| Septose phosphates | $[M-H]^- \rightarrow [HPO_3-H]^-$ | $[M-H]^-$ | $C_7H_{14}O_5$ | $[HPO_3-H]^-$ | 259 | 79 | *16* | - | | S7P produces pentose phosphate $[M-H]^- \rightarrow [HPO_3-H]^-$ in-source fragment (~0.25% relative area) |

| Analyte Group | Transition Name | Precursor Adduct | Neutral Loss | Product Ion | Precursor m/z | Product m/z | Primary Selectivity | Minor Selectivity | No Selectivity | Comments |
|---|---|---|---|---|---|---|---|---|---|---|
| Septose phosphates | $[M-H]^- \rightarrow [H_3PO_4-H]^-$ | $[M-H]^-$ | $C_7H_{12}O_6$ | $[H_3PO_4-H]^-$ | 259 | 97 | *16* | - | | No pentose phosphate fragment |

**Table S4**. Sugar phosphate LC-MRM method validation statistics.

| Analyte | Calibration Mix | RT (min) | Precursor Adduct | Precursor m/z | Product m/z | ISTD Normalization Transition | Calibration Range | Slope | Intercept | $R^2$ | LOD (fmol) |
|---|---|---|---|---|---|---|---|---|---|---|---|
| G6P | A | 16.2 | $[M-H]^-$ | 259.0 | 79.0 | 13C-F6P [M6-H]; HPO3 fragment (265 / 79) | 20 nM - 50 µM | 1.13E+00 | -4.53E-03 | 0.999 | 2.87E+02 |
| G6P | A | 16.2 | $[M-H]^-$ | 259.0 | 97.0 | 13C-F6P [M6-H]; H3PO4 fragment (265 / 97) | 100 nM - 50 µM | 1.06E+00 | -1.12E-02 | 0.998 | 6.52E+02 |
| G6P | A | 16.2 | $[M-H]^-$ | 259.0 | 169.0 | 13C-F6P [M6-H]; C3H7O6P fragment (265 / 172) | 500 nM - 50 µM | 8.29E-01 | -2.12E-02 | 0.998 | 1.53E+03 |
| G6P | A | 16.2 | $[M-H]^-$ | 259.0 | 199.0 | 13C-F6P [M6-H]; C3H7O6P fragment (265 / 172) | 500 nM - 50 µM | 1.35E+00 | -3.60E-02 | 0.998 | 1.76E+03 |
| G6P | A | 16.2 | $[M+Na]^-$ | 283.0 | 223.0 | 13C-F6P [M6+Na]; C6H7O6P fragment (289 / 235) | 500 nM - 50 µM | 7.64E-01 | -3.91E-03 | 0.999 | 3.53E+03 |
| G6P | A | 16.2 | $[M+Na]^+$ | 283.0 | 229.0 | 13C-F6P [M6+Na]; C6H7O6P fragment (289 / 235) | 2.5 µM - 50 µM | 1.28E-01 | 6.43E-03 | 0.998 | 4.47E+03 |
| G6P | A | 16.2 | $[M+Na]^+$ | 283.0 | 193.0 | 13C-F6P [M6+Na]; C3H7O6P fragment (283 / 196) | 2.5 µM - 50 µM | 1.55E-01 | -1.52E-03 | 0.998 | 2.46E+04 |
| F6P | B | 17.4 | $[M-H]^-$ | 259.0 | 79.0 | 13C-F6P [M6-H]; HPO3 fragment (265 / 79) | 20 nM - 50 µM | 1.05E+00 | -1.45E-03 | 0.998 | 1.77E+02 |
| F6P | B | 17.4 | $[M-H]^-$ | 259.0 | 97.0 | 13C-F6P [M6-H]; H3PO4 fragment (265 / 97) | 20 nM - 50 µM | 1.02E+00 | -8.95E-04 | 0.999 | 1.94E+02 |
| F6P | B | 17.4 | $[M-H]^-$ | 259.0 | 169.0 | 13C-F6P [M6-H]; C3H7O6P fragment (265 / 172) | 100 nM - 50 µM | 1.03E+00 | -7.96E-03 | 0.996 | 7.17E+02 |
| F6P | B | 17.4 | $[M+Na]^+$ | 283.0 | 193.0 | 13C-F6P [M6+Na]; C3H7O6P fragment (283 / 196) | 500 nM - 50 µM | 1.29E+00 | -3.39E-02 | 0.998 | 3.81E+03 |
| F6P | B | 17.4 | $[M+Na]^+$ | 283.0 | 229.0 | 13C-F6P [M6+Na]; C6H7O6P fragment (289 / 235) | 500 nM - 50 µM | 9.56E-01 | -2.24E-02 | 0.997 | 3.91E+03 |
| F6P | B | 17.4 | $[M-H]^-$ | 259.0 | 199.0 | 13C-F6P [M6-H]; C3H7O6P fragment (265 / 172) | 1 µM - 50 µM | 1.25E-01 | -3.86E-03 | 0.997 | 4.81E+03 |
| F6P | B | 17.4 | $[M+Na]^+$ | 283.0 | 223.0 | 13C-F6P [M6+Na]; C6H7O6P fragment (289 / 235) | 15 µM - 50 µM | 2.31E-02 | -1.30E-02 | 0.967 | 1.06E+05 |
| M6P | C | 17.4 | $[M-H]^-$ | 259.0 | 97.0 | 13C-F6P [M6-H]; H3PO4 fragment (265 / 97) | 20 nM - 50 µM | 8.74E-01 | 4.33E-04 | 0.998 | 2.33E+02 |
| M6P | C | 17.4 | $[M-H]^-$ | 259.0 | 79.0 | 13C-F6P [M6-H]; HPO3 fragment (265 / 79) | 100 nM - 50 µM | 9.26E-01 | -1.05E-02 | 0.997 | 7.58E+02 |
| M6P | C | 17.4 | $[M-H]^-$ | 259.0 | 169.0 | 13C-F6P [M6-H]; C3H7O6P fragment (265 / 172) | 500 nM - 50 µM | 5.10E-01 | -1.21E-02 | 0.997 | 1.47E+03 |
| M6P | C | 17.4 | $[M-H]^-$ | 259.0 | 199.0 | 13C-F6P [M6-H]; C3H7O6P fragment (265 / 172) | 500 nM - 50 µM | 1.22E+00 | -4.49E-02 | 0.996 | 2.08E+03 |
| M6P | C | 17.4 | $[M+Na]^+$ | 283.0 | 223.0 | 13C-F6P [M6+Na]; C6H7O6P fragment (289 / 235) | 1 µM - 50 µM | 6.09E-01 | -2.59E-02 | 0.998 | 6.81E+03 |
| M6P | C | 17.4 | $[M+Na]^+$ | 283.0 | 229.0 | 13C-F6P [M6+Na]; C6H7O6P fragment (289 / 235) | 2.5 µM - 50 µM | 7.03E-02 | 1.64E-03 | 0.998 | 1.69E+04 |
| M6P | C | 17.4 | $[M+Na]^+$ | 283.0 | 193.0 | 13C-F6P [M6+Na]; C3H7O6P fragment (283 / 196) | 2.5 µM - 50 µM | 1.36E-01 | 1.35E-02 | 0.995 | 2.00E+04 |
| M1P | C | 18.5 | $[M+Na]^+$ | 283.0 | 185.0 | 13C-G1P [M6+Na]; C6H10O5 fragment (289 / 191) | 20 nM - 50 µM | 8.02E-01 | -2.11E-03 | 0.998 | 2.64E+02 |
| M1P | C | 18.5 | $[M-H]^-$ | 259.0 | 79.0 | 13C-G1P [M6-H]; HPO3 fragment (265 / 79) | 20 nM - 50 µM | 5.10E-01 | -1.31E-03 | 0.997 | 3.47E+02 |
| M1P | C | 18.5 | $[M-H]^-$ | 259.0 | 97.0 | 13C-G1P [M6-H]; H3PO4 fragment (265 / 97) | 100 nM - 50 µM | 2.47E+00 | -2.84E-02 | 0.998 | 8.52E+02 |
| M1P | C | 18.5 | $[M-H]^-$ | 259.0 | 241.0 | 13C-F6P [M6-H]; C6H11O8P fragment (265 / 247) | 5 µM - 50 µM | 6.49E-01 | 4.97E-02 | 0.929 | 5.45E+04 |
| Gal1P | A | 18.7 | $[M+Na]^+$ | 283.0 | 185.0 | 13C-G1P [M6+Na]; C6H10O5 fragment (289 / 191) | 20 nM - 50 µM | 1.75E-01 | -6.80E-03 | 0.998 | 2.20E-02 |
| Gal1P | A | 18.7 | $[M-H]^-$ | 259.0 | 79.0 | 13C-G1P [M6-H]; HPO3 fragment (265 / 79) | 20 nM - 50 µM | 8.69E-01 | -3.41E-03 | 0.998 | 2.89E+02 |
| Gal1P | A | 18.7 | $[M-H]^-$ | 259.0 | 97.0 | 13C-G1P [M6-H]; H3PO4 fragment (265 / 97) | 20 nM - 50 µM | 1.29E+00 | -4.11E-03 | 0.996 | 4.80E+02 |
| Gal1P | A | 18.7 | $[M-H]^-$ | 259.0 | 241.0 | 13C-G1P [M6-H]; C6H11O8P fragment (265 / 247) | 100 nM - 50 µM | 3.84E-01 | -1.90E-03 | 0.997 | 8.32E+02 |
| G1P | A | 20.0 | $[M+Na]^-$ | 283.0 | 185.0 | 13C-G1P [M6+Na]; C6H10O5 fragment (289 / 191) | 20 nM - 50 µM | 9.16E-01 | -7.20E-04 | 0.999 | 3.22E+02 |
| G1P | A | 20.0 | $[M-H]^-$ | 259.0 | 79.0 | 13C-G1P [M6-H]; HPO3 fragment (265 / 79) | 100 nM - 50 µM | 9.38E-01 | -1.14E-02 | 0.998 | 7.25E+02 |
| G1P | A | 20.0 | $[M-H]^-$ | 259.0 | 241.0 | 13C-G1P [M6-H]; C6H11O8P fragment (265 / 247) | 100 nM - 50 µM | 9.33E-01 | -9.28E-03 | 0.998 | 8.73E+02 |
| G1P | A | 20.0 | $[M-H]^-$ | 259.0 | 97.0 | 13C-G1P [M6-H]; H3PO4 fragment (265 / 97) | 500 nM - 50 µM | 9.22E-01 | -1.98E-02 | 0.998 | 1.42E+03 |
| I1P | B | 20.3 | $[M-H]^-$ | 259.0 | 79.0 | 13C-G1P [M6-H]; HPO3 fragment (265 / 79) | 100 nM - 50 µM | 4.87E-01 | -5.12E-03 | 0.998 | 8.54E+02 |
| I1P | B | 20.3 | $[M-H]^-$ | 259.0 | 97.0 | 13C-G1P [M6-H]; H3PO4 fragment (265 / 97) | 10 µM - 50 µM | 7.60E-02 | -2.95E-02 | 0.996 | 2.35E+04 |

| Analyte | Calibration Mix | RT (min) | Precursor Adduct | Precursor m/z | Product m/z | ISTD Normalization Transition | Calibration Range | Slope | Intercept | $R^2$ | LOD (fmol) |
|---|---|---|---|---|---|---|---|---|---|---|---|
| I1P | B | 20.3 | $[M+Na]^+$ | 283.0 | 185.0 | 13C-G1P [M6+Na]; C6H10O5 fragment (289 / 191) | 2.5 µM - 50 µM | 5.07E-03 | 2.14E-03 | 0.997 | 2.74E+04 |
| I1P | B | 20.3 | $[M+Na]^+$ | 283.0 | 203.0 | 13C-G1P [M6-H]; H3PO4 fragment (265 / 97) | 500 nM - 50 µM | 1.62E-02 | -1.55E-03 | 0.997 | 7.88E+03 |
| I1P | B | 20.3 | $[M-H]^-$ | 259.0 | 241.0 | 13C-G1P [M6-H]; C6H11O8P fragment (265 / 247) | 5 µM - 50 µM | 1.11E-02 | 8.70E-05 | 0.993 | 3.51E+04 |
| F1P | B | 23.7 | $[M-H]^-$ | 259.0 | 97.0 | 13C-G1P [M6-H]; H3PO4 fragment (265 / 97) | 20 nM - 50 µM | 4.10E+00 | -1.20E-02 | 0.997 | 2.91E+02 |
| F1P | B | 23.7 | $[M-H]^-$ | 259.0 | 79.0 | 13C-G1P [M6-H]; HPO3 fragment (265 / 79) | 100 nM - 50 µM | 5.50E-01 | -5.36E-03 | 0.998 | 7.08E+02 |
| F1P | B | 23.7 | $[M-H]^-$ | 259.0 | 169.0 | 13C-F6P [M6-H]; C3H7O6P fragment (265 / 172) | 500 nM - 50 µM | 4.99E-01 | -1.25E-02 | 0.999 | 1.87E+03 |
| F1P | B | 23.7 | $[M+Na]^+$ | 283.0 | 229.0 | 13C-G1P [M6-H]; C6H11O8P fragment (265 / 247) | 5 µM - 50 µM | 1.21E-02 | 1.37E-03 | 0.998 | 2.46E+04 |
| F1P | B | 23.7 | $[M-H]^-$ | 259.0 | 199.0 | 13C-F6P [M6-H]; C3H7O6P fragment (265 / 172) | 15 µM - 50 µM | 4.62E-03 | 6.45E-03 | 0.982 | 7.37E+04 |
| F1P | B | 23.7 | $[M+Na]^+$ | 283.0 | 193.0 | 13C-F6P [M6+Na]; C3H7O6P fragment (283 / 196) | 5 µM - 50 µM | 2.98E-02 | 1.88E-02 | 0.986 | 6.97E+03 |
| R5P | A | 15.7 | $[M-H]^-$ | 229.0 | 79.0 | 13C-F6P [M6-H]; HPO3 fragment (265 / 79) | 100 nM - 50 µM | 8.06E-02 | -5.68E-03 | 0.999 | 6.48E+02 |
| R5P | A | 15.7 | $[M-H]^-$ | 229.0 | 97.0 | 13C-F6P [M6-H]; H3PO4 fragment (265 / 97) | 100 nM - 50 µM | 2.00E-01 | -1.55E-02 | 0.998 | 1.10E+03 |
| R5P | A | 15.7 | $[M+Na]^+$ | 253.0 | 119.0 | 13C-F6P [M6+Na]; C6H7O6P fragment (283 / 235) | 500 nM - 50 µM | 5.33E-01 | -1.97E-01 | 0.999 | 2.04E+03 |
| Xu5P | A | 20.7 | $[M-H]^-$ | 229.0 | 79.0 | 13C-G1P [M6-H]; HPO3 fragment (265 / 79) | 100 nM - 50 µM | 2.98E-02 | -2.69E-03 | 0.998 | 8.04E+02 |
| Xu5P | A | 20.7 | $[M-H]^-$ | 229.0 | 97.0 | 13C-G1P [M6-H]; H3PO4 fragment (265 / 97) | 100 nM - 50 µM | 1.63E-01 | -1.13E-02 | 0.999 | 6.82E+02 |
| Xu5P | A | 20.7 | $[M+Na]^+$ | 253.0 | 163.0 | 13C-G1P [M6+Na]; C6H10O5 fragment (289 / 191) | 500 nM - 50 µM | 6.09E-03 | -1.49E-03 | 0.999 | 5.54E+03 |
| Ru5P | B | 21.6 | $[M-H]^-$ | 229.0 | 79.0 | 13C-G1P [M6-H]; HPO3 fragment (265 / 79) | 100 nM - 50 µM | 3.99E-01 | -4.80E-03 | 0.998 | 7.38E+02 |
| Ru5P | B | 21.6 | $[M-H]^-$ | 229.0 | 97.0 | 13C-G1P [M6-H]; H3PO4 fragment (265 / 97) | 100 nM - 50 µM | 2.22E+00 | -2.13E-02 | 0.996 | 6.49E+02 |
| Ru5P | B | 21.6 | $[M+Na]^+$ | 253.0 | 163.0 | 13C-G1P [M6+Na]; C6H10O5 fragment (289 / 191) | 500 nM - 50 µM | 3.98E-03 | -1.06E-03 | 0.999 | 4.66E+03 |
| R1P | C | 23.2 | $[M-H]^-$ | 229.0 | 79.0 | 13C-G1P [M6-H]; HPO3 fragment (265 / 79) | 100 nM - 50 µM | 9.22E-02 | -1.47E-03 | 0.997 | 1.08E+02 |
| R1P | C | 23.2 | $[M-H]^-$ | 229.0 | 97.0 | 13C-G1P [M6-H]; H3PO4 fragment (265 / 97) | 100 nM - 50 µM | 9.16E-02 | -1.52E-03 | 0.994 | 3.13E+02 |
| AcGN6P | A | 15.3 | $[M-H]^-$ | 300.0 | 79.0 | 13C-F6P [M6-H]; HPO3 fragment (265 / 79) | 20 nM - 50 µM | 9.30E-02 | -3.21E-03 | 0.999 | 1.99E+02 |
| AcGN6P | A | 15.3 | $[M-H]^-$ | 300.0 | 97.0 | 13C-F6P [M6-H]; H3PO4 fragment (265 / 97) | 100 nM - 50 µM | 9.99E-02 | -3.39E-03 | 0.998 | 1.82E+02 |
| GN6P | B | 3.5 | $[M-H]^-$ | 258.0 | 97.0 | 13C-F6P [M6-H]; H3PO4 fragment (265 / 97) | 20 nM - 50 µM | 7.73E-02 | -3.38E-03 | 0.998 | 2.54E+02 |
| GN6P | B | 3.5 | $[M-H]^-$ | 258.0 | 199.0 | 13C-F6P [M6-H]; HPO3 fragment (265 / 79) | 20 nM - 50 µM | 3.12E-02 | -2.41E-04 | 0.999 | 2.61E+02 |
| S7P | C | 16.9 | $[M-H]^-$ | 289.0 | 79.0 | 13C-F6P [M6-H]; HPO3 fragment (265 / 79) | 20 nM - 50 µM | 1.17E-01 | -3.08E-03 | 0.998 | 1.60E+02 |
| S7P | C | 16.9 | [M-H] | 289.0 | 97.0 | 13C-F6P [M6-H]; H3PO4 fragment (265 / 97) | 20 nM - 50 µM | 1.15E-01 | -3.47E-03 | 0.998 | 1.95E+02 |

**Table S5**. Sugar phosphate quantitation results for mouse liver, kidney, and brain extracts.

| Analyte | RT (min) | Precursor Adduct | Precursor m/z | Product m/z | LOD (fmol on column) | Liver (fmol / mg tissue) | Liver - CV (%) | Kidney (fmol / mg tissue) | Kidney - CV (%) | Brain (fmol / mg tissue) | Brain - CV (%) |
| --- | --- | --- | --- | --- | --- | --- | --- | --- | --- | --- | --- |
| G6P | 16.2 | $[M-H]^-$ | 259.0 | 79.0 | 2.87E+02 | 1.56E+05 | 13.8 | 1.44E+04 | 4.8 | 4.91E+03 | 22.0 |
| G6P | 16.2 | $[M-H]^-$ | 259.0 | 97.0 | 6.52E+02 | 1.59E+05 | 13.8 | 1.66E+04 | 4.0 | 6.24E+03 | 15.8 |
| G6P | 16.2 | $[M-H]^-$ | 259.0 | 169.0 | 1.53E+03 | 1.58E+05 | 15.0 | 2.09E+04 | 3.6 | 8.43E+03 | 22.9 |
| G6P | 16.2 | $[M-H]^-$ | 259.0 | 199.0 | 1.76E+03 | 1.72E+05 | 12.2 | 2.48E+04 | 8.1 | 1.14E+04 | 8.7 |
| G6P | 16.2 | $[M+Na]^-$ | 283.0 | 223.0 | 3.53E+03 | 1.86E+05 | 12.5 | - | - | - | - |
| G6P | 16.2 | $[M+Na]^+$ | 283.0 | 229.0 | 4.47E+03 | 1.86E+05 | 12.5 | - | - | - | - |
| G6P | 16.2 | $[M+Na]^+$ | 283.0 | 193.0 | 2.46E+04 | 1.61E+05 | 22.2 | - | - | - | - |
| F6P | 17.4 | $[M-H]^-$ | 259.0 | 79.0 | 1.77E+02 | 4.95E+04 | 12.0 | 2.07E+04 | 14.1 | 2.54E+03 | 15.7 |
| F6P | 17.4 | $[M-H]^-$ | 259.0 | 97.0 | 1.94E+02 | 5.02E+04 | 13.5 | 2.11E+04 | 17.5 | 1.94E+03 | 28.7 |
| F6P | 17.4 | $[M-H]^-$ | 259.0 | 169.0 | 7.17E+02 | 5.04E+04 | 10.2 | 2.33E+04 | 16.8 | - | - |
| F6P | 17.4 | $[M+Na]^+$ | 283.0 | 193.0 | 3.81E+03 | 6.08E+04 | 12.6 | 3.18E+04 | 14.7 | - | - |
| F6P | 17.4 | $[M+Na]^+$ | 283.0 | 229.0 | 3.91E+03 | 5.10E+04 | 11.8 | 2.80E+04 | 9.1 | - | - |
| F6P | 17.4 | $[M-H]^-$ | 259.0 | 199.0 | 4.81E+03 | - | - | - | - | - | - |
| F6P | 17.4 | $[M+Na]^+$ | 283.0 | 223.0 | 1.06E+05 | - | - | - | - | - | - |
| M6P | 17.4 | $[M-H]^-$ | 259.0 | 97.0 | 2.33E+02 | - | - | - | - | - | - |
| M6P | 17.4 | $[M-H]^-$ | 259.0 | 79.0 | 7.58E+02 | - | - | - | - | - | - |
| M6P | 17.4 | $[M-H]^-$ | 259.0 | 169.0 | 1.47E+03 | - | - | - | - | - | - |
| M6P | 17.4 | $[M-H]^-$ | 259.0 | 199.0 | 2.08E+03 | - | - | - | - | - | - |
| M6P | 17.4 | $[M+Na]^+$ | 283.0 | 223.0 | 6.81E+03 | - | - | - | - | - | - |
| M6P | 17.4 | $[M+Na]^+$ | 283.0 | 229.0 | 1.69E+04 | - | - | - | - | - | - |
| M6P | 17.4 | $[M+Na]^+$ | 283.0 | 193.0 | 2.00E+04 | - | - | - | - | - | - |
| M1P* | 18.5 | $[M+Na]^+$ | 283.0 | 185.0 | 2.64E+02 | 6.00E+04 | 8.1 | 3.87E+04 | 6.6 | 3.22E+03 | 6.1 |
| M1P* | 18.5 | $[M-H]^-$ | 259.0 | 79.0 | 3.47E+02 | 4.90E+04 | 8.5 | 3.31E+04 | 8.2 | 2.98E+03 | 5.0 |
| M1P* | 18.5 | $[M-H]^-$ | 259.0 | 97.0 | 8.52E+02 | 6.23E+04 | 11.0 | 3.64E+04 | 12.7 | 5.88E+03 | 7.1 |
| M1P* | 18.5 | $[M-H]^-$ | 259.0 | 241.0 | 5.45E+04 | 5.51E+04 | 7.3 | 3.73E+04 | 6.6 | 3.24E+03 | 20.7 |
| Gal1P* | 18.7 | $[M+Na]^+$ | 283.0 | 185.0 | 2.20E-02 | 6.00E+04 | 8.1 | 3.87E+04 | 6.6 | 3.22E+03 | 6.1 |
| Gal1P* | 18.7 | $[M-H]^-$ | 259.0 | 79.0 | 2.89E+02 | 4.90E+04 | 8.5 | 3.31E+04 | 8.2 | 2.98E+03 | 5.0 |
| Gal1P* | 18.7 | $[M-H]^-$ | 259.0 | 97.0 | 4.80E+02 | 6.23E+04 | 11.0 | 3.64E+04 | 12.7 | 5.88E+03 | 7.1 |
| Gal1P* | 18.7 | $[M-H]^-$ | 259.0 | 241.0 | 8.32E+02 | 5.51E+04 | 7.3 | 3.73E+04 | 6.6 | 3.24E+03 | 20.7 |
| G1P | 20.0 | $[M+Na]^-$ | 283.0 | 185.0 | 3.22E+02 | 1.62E+04 | 10.1 | 1.85E+03 | 26.5 | 1.49E+03 | 17.3 |
| G1P | 20.0 | $[M-H]^-$ | 259.0 | 79.0 | 7.25E+02 | 2.19E+04 | 11.3 | 1.30E+04 | 4.5 | 2.89E+04 | 9.5 |
| G1P | 20.0 | $[M-H]^-$ | 259.0 | 241.0 | 8.73E+02 | 1.60E+04 | 9.7 | - | - | - | - |

| Analyte | RT (min) | Precursor Adduct | Precursor m/z | Product m/z | LOD (fmol on column) | Liver (fmol / mg tissue) | Liver - CV (%) | Kidney (fmol / mg tissue) | Kidney - CV (%) | Brain (fmol / mg tissue) | Brain - CV (%) |
|---|---|---|---|---|---|---|---|---|---|---|---|
| G1P | 20.0 | $[M-H]^-$ | 259.0 | 97.0 | 1.42E+03 | 2.35E+04 | 7.4 | 9.59E+03 | 7.8 | 9.60E+03 | 2.8 |
| I1P | 20.3 | $[M-H]^-$ | 259.0 | 79.0 | 8.54E+02 | - | - | - | - | - | - |
| I1P | 20.3 | $[M-H]^-$ | 259.0 | 97.0 | 2.35E+04 | - | - | - | - | - | - |
| I1P | 20.3 | $[M+Na]^+$ | 283.0 | 185.0 | 2.74E+04 | - | - | - | - | - | - |
| I1P | 20.3 | $[M+Na]^+$ | 283.0 | 203.0 | 7.88E+03 | - | - | - | - | 8.02E+04 | 22.1 |
| I1P | 20.3 | $[M-H]^-$ | 259.0 | 241.0 | 3.51E+04 | - | - | - | - | - | - |
| F1P | 23.7 | $[M-H]^-$ | 259.0 | 97.0 | 2.91E+02 | 6.19E+04 | 12.8 | 6.14E+04 | 18.8 | 1.09E+04 | 11.7 |
| F1P | 23.7 | $[M-H]^-$ | 259.0 | 79.0 | 7.08E+02 | 6.58E+04 | 13.3 | 6.77E+04 | 17.9 | 1.18E+04 | 9.7 |
| F1P | 23.7 | $[M-H]^-$ | 259.0 | 169.0 | 1.87E+03 | 7.13E+04 | 15.4 | 7.84E+04 | 18.9 | 1.81E+04 | 9.5 |
| F1P | 23.7 | $[M+Na]^+$ | 283.0 | 229.0 | 2.46E+04 | - | - | - | - | - | - |
| F1P | 23.7 | $[M-H]^-$ | 259.0 | 199.0 | 7.37E+04 | - | - | - | - | - | - |
| F1P | 23.7 | $[M+Na]^+$ | 283.0 | 193.0 | 6.97E+03 | - | - | - | - | - | - |
| R5P | 15.7 | $[M-H]^-$ | 229.0 | 79.0 | 6.48E+02 | 3.77E+03 | 18.0 | 1.33E+03 | 8.7 | 2.22E+03 | 6.9 |
| R5P | 15.7 | $[M-H]^-$ | 229.0 | 97.0 | 1.10E+03 | 4.80E+03 | 23.2 | 1.64E+03 | 8.1 | 3.04E+03 | 8.6 |
| R5P | 15.7 | $[M+Na]^+$ | 253.0 | 119.0 | 2.04E+03 | 2.35E+04 | 12.0 | 2.08E+04 | 8.5 | 3.30E+04 | 6.8 |
| Xu5P | 20.7 | $[M-H]^-$ | 229.0 | 79.0 | 8.04E+02 | 2.19E+03 | 14.6 | 2.79E+03 | 19.3 | 8.64E+02 | 13.7 |
| Xu5P | 20.7 | $[M-H]^-$ | 229.0 | 97.0 | 6.82E+02 | 2.78E+03 | 18.2 | 2.21E+03 | 12.4 | 1.12E+03 | 17.5 |
| Xu5P | 20.7 | $[M+Na]^+$ | 253.0 | 163.0 | 5.54E+03 | - | - | - | - | - | - |
| Ru5P | 21.6 | $[M-H]^-$ | 229.0 | 79.0 | 7.38E+02 | 1.40E+03 | 16.1 | 1.17E+03 | 9.2 | 1.62E+03 | 14.2 |
| Ru5P | 21.6 | $[M-H]^-$ | 229.0 | 97.0 | 6.49E+02 | 9.00E+02 | 10.4 | 8.87E+02 | 6.4 | 1.62E+03 | 12.9 |
| Ru5P | 21.6 | $[M+Na]^+$ | 253.0 | 163.0 | 4.66E+03 | - | - | - | - | - | - |
| R1P | 23.2 | $[M-H]^-$ | 229.0 | 79.0 | 1.08E+02 | 1.25E+04 | 5.5 | 2.01E+04 | 12.0 | 1.93E+04 | 11.4 |
| R1P | 23.2 | $[M-H]^-$ | 229.0 | 97.0 | 3.13E+02 | 1.49E+04 | 5.8 | 1.54E+04 | 9.1 | 1.69E+04 | 9.7 |
| AcGN6P | 15.3 | $[M-H]^-$ | 300.0 | 79.0 | 1.99E+02 | 1.90E+03 | 9.5 | 2.72E+03 | 5.5 | 6.77E+02 | 6.4 |
| AcGN6P | 15.3 | $[M-H]^-$ | 300.0 | 97.0 | 1.82E+02 | 1.93E+03 | 8.9 | 3.62E+03 | 6.5 | 1.02E+03 | 9.1 |
| GN6P | 3.5 | $[M-H]^-$ | 258.0 | 97.0 | 2.54E+02 | - | - | - | - | - | - |
| GN6P | 3.5 | $[M-H]^-$ | 258.0 | 199.0 | 2.61E+02 | - | - | - | - | - | - |
| S7P | 16.9 | $[M-H]^-$ | 289.0 | 79.0 | 1.60E+02 | 1.49E+04 | 11.1 | 6.05E+03 | 17.1 | 1.39E+03 | 20.9 |
| S7P | 16.9 | [M-H] | 289.0 | 97.0 | 1.95E+02 | 1.52E+04 | 11.2 | 6.07E+03 | 17.1 | 1.52E+03 | 23.2 |

**Notes:** Samples were resuspended at 40 µL/mg of tissue and 10 µL was injected onto the column; divide fmol/mg of tissue values by 4 to obtain fmol on column values. Gal1P and M1P could not be distinguished; reported values are for Gal1P + M1P. No value reported indicates a quantity was below the LOD.
